# Deep Learning–Enabled Label-Free Quantification of Polyploid Breast Cancer Cells

**DOI:** 10.64898/2026.12.13.772595

**Authors:** Hsi-Chun Wang, Kexin Sun, Pei-Ru Lin, Will Ye, Hsiao-Chun Chen, Yuan Zhang, Yushu Ma, Yu-Chih Chen

## Abstract

Polyploid giant cancer cells (PGCCs) represent a treatment-resistant cell state associated with breast cancer recurrence and therapeutic failure. However, conventional PGCC detection relies on fluorescence microscopy, requiring multiple staining reagents, three imaging channels, autofocus steps, and filter switching. These requirements limit screening throughput, increase experimental variability and reagent costs. Here, we developed a deep learning-based, label-free imaging platform integrating convolutional neural networks (CNNs) and quantitative morphological features to identify PGCCs directly from phase-contrast images. The platform enables simultaneous assessment of cytotoxicity and treatment-associated PGCC enrichment. The combined model achieved high classification accuracy (AUC = 0.994), outperforming either approach alone. It generalized to previously unseen compounds with distinct mechanisms of action (AUC = 0.96–1.00) and accurately classified PGCCs in SUM149 cells without cell-line-specific retraining or threshold adjustment (AUC = 0.94–0.99). Its PGCC quantification was consistent with fluorescence-based measurements across cell lines and treatment conditions. Following feature-model recalibration, the platform also supported imaging at 4× magnification, further enhancing screening potential. Compared with fluorescence-based detection, single-channel phase-contrast imaging with a single autofocus step reduces image acquisition time by approximately 10-fold, while eliminating staining-related variability and reagent costs. Using this approach, we evaluated NVP-BGT226, a dual PI3K/mTOR inhibitor, as a candidate anti-PGCC agent capable of selectively inhibiting pre-induced PGCCs. Transcriptomic analysis implicated changes in mitotic regulation, cytoskeletal organization, and protein synthesis as potential mechanisms of activity. Collectively, this platform provides a faster, reproducible, and scalable approach for label-free PGCC phenotyping and high-throughput discovery of therapies targeting polyploidy-associated treatment resistance in breast cancer.

## Introduction

Breast cancer (BC) is the most common malignancy among women worldwide, with 2.3 million new cases in 2020.^1^ Despite therapeutic advances, triple-negative breast cancer (TNBC) remains highly aggressive and treatment-resistant due to its genomic instability and lack of hormone receptor and HER2 expression.^2–6^ Although chemotherapy remains a cornerstone of treatment, resistance develops through mechanisms including intratumoral heterogeneity,^7, 8^ epithelial-mesenchymal transition,^9, 10^ and cancer stem-like cell populations.^11, 12^ Emerging therapies, including immunotherapy,^13, 14^ antibody-drug conjugates,^15^ and PARP inhibitors,^16–20^ benefit selected patients but remain limited by heterogeneous responses and acquired resistance.^21–25^ Thus, novel strategies are needed to overcome therapeutic failure. Polyploid giant cancer cells (PGCCs) represent an emerging treatment-resistant cell state that may contribute to tumor recurrence. ^26–28^ Arising through genome duplication mechanisms, PGCCs contain multiple or enlarged nuclei with additional chromosome sets.^26, 29–35^ Approximately 50% of breast tumors exhibit polyploidy,^36–40^ which can be promoted by chemotherapy and other therapeutic stresses.^41, 42^ PGCCs exhibit enhanced resistance to treatment-induced cell death and can persist after therapy, subsequently generating proliferative progeny that may drive tumor regrowth and relapse.^43, 44^ Consistent with this model, *in vivo* studies demonstrate that suppressing PGCC formation enhances chemotherapy efficacy in cancer models. These findings support targeting PGCCs to improve TNBC treatment.

Despite the emerging role of PGCCs in therapeutic resistance, effective strategies to selectively eliminate these cells remain limited. Although PGCCs frequently exhibit activation of mitotic checkpoint,^37–40^ DNA damage response, proteostasis, survival, and stemness pathways,^45–54^ they arise through diverse mechanisms, including mitotic slippage, cytokinesis failure, endoreduplication, and cell fusion.^36–40^ Thus, PGCCs represent a heterogeneous and reversible cell state rather than a population defined by a universal genetic dependency. This biological complexity limits target-centric therapeutic strategies and highlights the need for phenotypic screening to identify compounds that directly suppress PGCCs, followed by target deconvolution to uncover actionable vulnerabilities. A major technical barrier to this approach is the lack of scalable platforms for selectively quantifying PGCCs during drug screening. Conventional viability assays primarily measure bulk cell responses and cannot distinguish effects on PGCCs from those on non-PGCCs. Flow cytometry, although widely used for PGCC studies, is labor-intensive, low-throughput, and limited to endpoint measurements.^55, 56^ Despite advances in image-based cell analysis,^57–59^ its application to PGCC-targeted drug discovery remains limited. To address this gap, we developed a high-throughput single-cell morphological profiling platform that enables robust identification and quantification of PGCCs and non-PGCCs.^60–62^ Using this platform, we screened 2,726 compounds across 6 cancer cell lines and identified promising anti-PGCC candidates, establishing a scalable foundation for phenotypic drug discovery targeting cancer polyploidy.

Despite our preliminary success in fluorescence-based single-cell PGCC quantification, *fluorescence assays remain a major bottleneck because they require staining, washing, increasing experimental cost, introducing batch-to-batch variability, and limiting imaging throughput.*^63–71^ Moreover, staining precludes continuous monitoring of PGCC dynamics and may perturb cell physiology. Label-free imaging offers a powerful alternative to conventional fluorescence-based cell analysis by assessing cellular identity and functional states directly from intrinsic morphological features captured using brightfield, phase-contrast, or quantitative phase microscopy.^72–76^ Unlike fluorescence-based approaches, which require antibodies, chemical dyes, or genetically encoded reporters, label-free detection eliminates staining procedures, preserving cell viability and minimizing sample loss.^63–66^ This is particularly valuable for fragile or limited biological specimens, including primary patient samples, stem cells, organoids, neurons, and rare cell populations. By eliminating labeling reagents and associated preparation steps, label-free imaging also substantially reduces experimental costs and simplifies workflows, making large-scale phenotypic screening more accessible.^65, 67^ A major advantage is its potential to substantially increase imaging throughput.^68–71^ Fluorescence microscopy often involves sequential acquisition across multiple channels, each requiring relatively long exposure times (tens to hundreds of milliseconds), whereas label-free imaging typically requires only a single, rapid acquisition (a few to tens of milliseconds). This can markedly accelerate image collection and enable analysis of millions of individual cells. Furthermore, eliminating staining reduces technical variability associated with reagent concentrations, incubation conditions, and washing procedures, improving experimental consistency and reproducibility. ^70, 71, 77, 78^ Because label-free imaging is non-destructive, it also enables longitudinal monitoring of living cells with reduced concerns about phototoxicity, photobleaching, or staining-induced physiological perturbations. ^74, 75, 79–84^ This facilitates investigation of dynamic cellular processes, including migration, proliferation, differentiation, and therapeutic responses. Despite these advantages and the growing promise of label-free imaging, no label-free detection method has yet been established for identifying and quantifying PGCCs. Developing such an approach would fill an important methodological gap and enable scalable, longitudinal characterization of PGCCs without the limitations of fluorescence-based assays.

In this study, we developed a deep learning-based label-free approach for PGCC detection by integrating CNN-based and feature-based models to achieve both high predictive accuracy and interpretability. The model demonstrated strong generalizability by accurately classifying PGCCs across drugs with distinct mechanisms and in a new cell line not included in the training dataset, as well as images acquired at a lower magnification. These results highlight the robustness, scalability, and translational potential of our label-free detection framework. Leveraging this platform, we identified NVP-BGT226 (BGT226) as a novel PGCC inhibitor and performed preliminary RNA-seq analyses to characterize its molecular effects and explore potential mechanisms of action.

## Methods

### Single-cell experiments for label-free identification inhibitors of PGCCs

MDA-MB-231 and SUM149 breast cancer cells were used for label-free PGCC identification experiments. Compounds were prepared as 10 mM stock solutions in DMSO or PBS and diluted to a final treatment concentration of 1 µM. Cells were harvested using 0.05% Trypsin/EDTA (Gibco, 25200) and seeded into 6-well plates at 50,000 cells per well in 2 mL of culture medium. After 24 h, cells were treated with compounds at 1 µM for 48 h. Each treatment was performed in a separate well, with untreated cells included as controls. After treatment, cells were stained for 30 min with 0.3 µM Calcein AM (Biotium, 80011-2), 0.6 µM Ethidium homodimer-1 (Invitrogen, L3224), and 8 µM Hoechst 33342 (Thermo Scientific, 62249). Images were acquired using a 10× phase-contrast objective in phase-contrast, FITC, TRITC, and DAPI channels. Fluorescence images served as ground truth for cell identification and viability assessment, whereas the corresponding phase-contrast images were used for label-free PGCC identification. A custom MATLAB program (version 2022b) was developed to quantify PGCCs and non-PGCCs in three steps: (1) nuclear segmentation based on Hoechst staining, (2) cell viability classification, and (3) PGCC identification based on nuclear size, as described in our previous work.^60, 75, 85, 86^

### Development and Validation of a Label-Free PGCC Classification Pipeline

To develop a label-free approach for predicting PGCCs from phase-contrast images, we established a pipeline that integrates a convolutional neural network (CNN) with morphological features, using fluorescence-based nuclear measurements exclusively to generate reference annotations (**Fig. 1**). Raw microscopy images were first processed using Cellpose to segment individual cells based solely on the phase-contrast channel. The Hoechst-stained nuclear channel was used only to classify segmented cells as PGCCs or non-PGCCs for annotation. Cells with a nuclear area greater than 1,875 pixels were classified as PGCCs, whereas all others were classified as non-PGCCs. This threshold was validated in our previous publications.^60–62^ Objects smaller than 300 pixels were excluded to eliminate debris and dead cells. Cells touching the image borders were also excluded because truncated segmentation masks can lead to underestimation of nuclear area and consequently misclassification of PGCCs as non-PGCCs. These exclusion criteria follow established object-level quality-control practices in quantitative image analysis. Importantly, nuclear information was used exclusively for reference annotation and was never provided as model input; all label-free predictions were generated from phase-contrast images alone.

**Figure 1.**
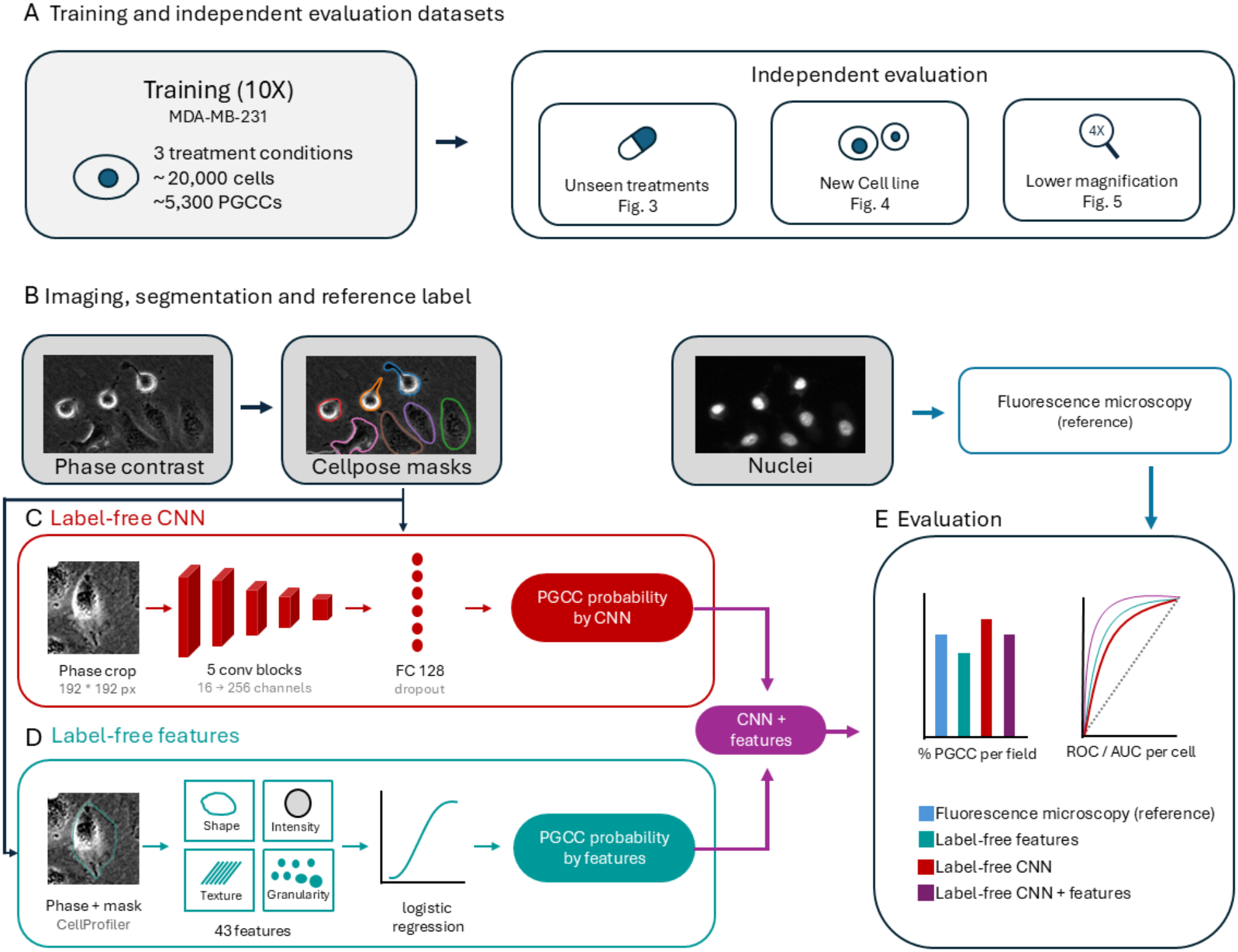
Study design and label-free PGCC classification pipeline. (A) Model development and independent evaluation. Models were trained on 10× phase-contrast images of control-, docetaxel-, and alisertib-treated MDA-MB-231 cells. Independent testing included unseen compounds, a different cell line, and lower-magnification images. (B) Cellpose-based segmentation of phase-contrast images. Fluorescence microscopy provided nuclear-area-based PGCC reference labels exclusively for training and evaluation, not as model inputs. (C) CNN architecture. Training used PGCCs and non-PGCCs with rotation/flip augmentation. (D) Morphological feature-based classification. CellProfiler extracted shape, intensity, texture, and granularity morphological features and 43 features were selected after filtering. Standardized features were used to train a balanced logistic regression model. The combined model averaged CNN and feature-based probabilities. Classification thresholds were determined by training cross-validation to match reference PGCC counts and fixed for all independent datasets. (E) Model performance was assessed by comparing predicted and reference PGCC percentages across image fields and evaluating per-cell classification using ROC curves and AUC.

Cellpose segmentation masks were imported into CellProfiler as objects, and 241 per-cell measurements of shape, intensity, granularity and texture were extracted from the phase-contrast channel only.^87^ Texture was measured at two scales (offsets of 3 and 10 pixels, approximately 2 and 6.5 µm) and averaged over the four directions. Intensity features were normalized to the background brightness of each field. Features that were missing, constant, or dependent on cell orientation or position were removed, as were redundant size proxies, and highly correlated features (Spearman |ρ| ≥ 0.95) were grouped with one representative retained per group. This yielded 43 features, including cell area (Supplementary Section S1, **Table S1 to S3**).

The CNN architecture comprised five convolutional blocks, each consisting of a 3 × 3 convolutional layer (16, 32, 64, 128, and 256 filters, respectively; padding = 1), followed by ReLU activation and 2 × 2 max pooling. This architecture progressively reduced the 192 × 192-pixel input to a 6 × 6 × 256 feature map. The resulting feature map was flattened and passed through a fully connected layer with 128 units, ReLU activation, and dropout (p = 0.3), followed by a two-unit output layer with softmax activation to estimate the probability of each cell being a PGCC. The network contained approximately 1.6 million trainable parameters. To assess sensitivity to architecture, CNNs with three, four, or six convolutional blocks were trained with otherwise identical procedures, data, and fold assignments. Performance on held-out training fields varied little across depths (AUC 0.986 to 0.988; specificity at 90% sensitivity 0.968 to 0.972; **Table S4**), and the five-block architecture was retained. Before CNN inference, each unmasked phase-contrast image crop was normalized using the median phase intensity of the background region outside all segmented cells in the corresponding field. The background intensity was subtracted to center background regions near zero, thereby representing cellular contrast relative to the local background and minimizing field-to-field illumination variability. Morphological features were classified using logistic regression. The final combined model score was calculated as the arithmetic mean of the CNN and logistic regression output probabilities; for 4× images, the CNN weight was re-selected on calibration fields, as described below. To evaluate alternative classifiers for morphological feature-based prediction, we also tested four established tabular classification methods using the same feature set: XGBoost, LightGBM, and CatBoost,^88–90^ which are gradient-boosted decision tree algorithms that sequentially build ensembles of trees to improve predictions by correcting errors from previous iterations; and TabPFN, a transformer-based foundation model pretrained on synthetic tabular datasets that enables prediction on small tabular datasets without task-specific model training.^91^

Models were trained using 10× phase-contrast images of untreated control-, docetaxel-, and alisertib-treated MDA-MB-231 cells collected from two independent experiments (**Fig. 2**). All other treatment conditions were withheld for independent evaluation. Model performance on the training dataset was estimated using five-fold cross-validation, with folds assigned at the image-field level to prevent cells from the same field from being distributed across training and validation sets. In each round, models were trained on four-fifths of the image fields, with 20% of the training fields from each well reserved for early stopping, and evaluated on the held-out fifth. The five trained CNN models were subsequently ensembled by averaging their predicted probabilities, while the logistic regression model was refitted using all training cells. These finalized models were then applied without further modification to independently evaluate the remaining MDA-MB-231 treatment conditions and the unseen SUM149 cell line (**Fig. 3,4**). The PGCC classification threshold was determined using cross-validation predictions from the training dataset to match the number of PGCCs identified by the size-based reference criterion. This threshold was fixed before independent evaluation and was not adjusted using any test data.

**Figure 2.**
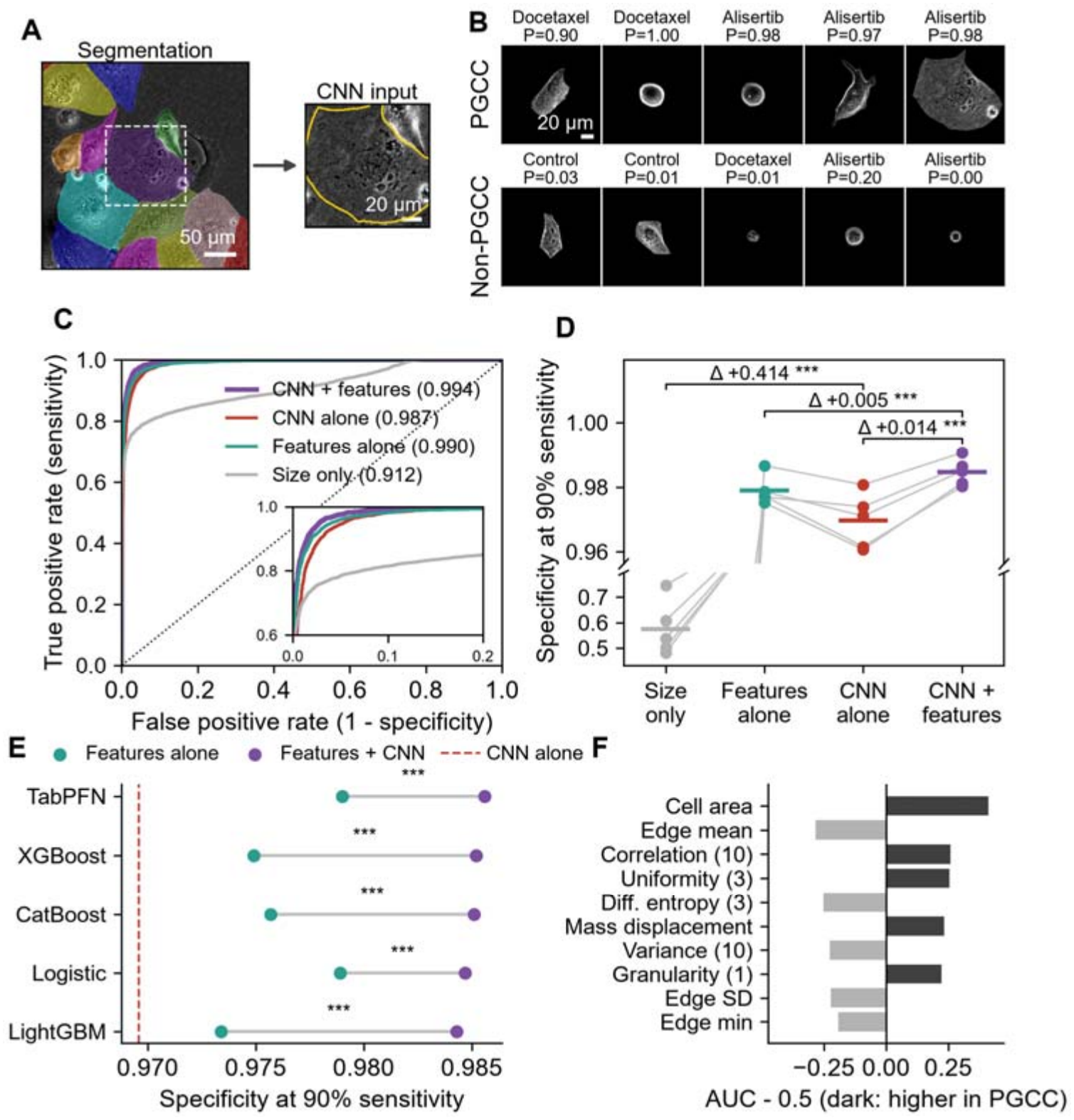
Combining CNN predictions with morphological features improves label-free PGCC classification. Analysis included 20,198 MDA-MB-231 cells (5,308 PGCCs) from control-, docetaxel-, and alisertib-treated wells across two independent experiments. (A) Cellpose segmentation and extraction of 192 × 192-pixel cell-centered CNN inputs from phase-contrast images. (B) Representative PGCCs and non-PGCCs, with background masked and contrast adjusted for visualization. P indicates the combined model’s predicted PGCC probability. (C) ROC curves comparing the combined CNN + features model, CNN alone, feature logistic regression, and cell-area-only classification against fluorescence-based reference labels. (D) Specificity at 90% sensitivity across five held-out rounds. CellProfiler features outperformed CNN alone, while their combination achieved the highest specificity. Improvements over CNN alone and features alone were significant; CNN also outperformed size-only classification. (E) Performance of five feature-based models (logistic regression, TabPFN, XGBoost, LightGBM, and CatBoost), individually and combined with CNN. CNN integration improved all models, and all combined models outperformed CNN alone. (F) Top 10 morphological features ranked by single-feature AUC − 0.5 using training fields. Dark bars indicate higher values in PGCCs. Features include cell area, edge intensity, texture correlation, angular second moment, difference entropy, intensity mass displacement, texture variance, granularity, and edge-intensity variability and minimum.

**Figure 3.**
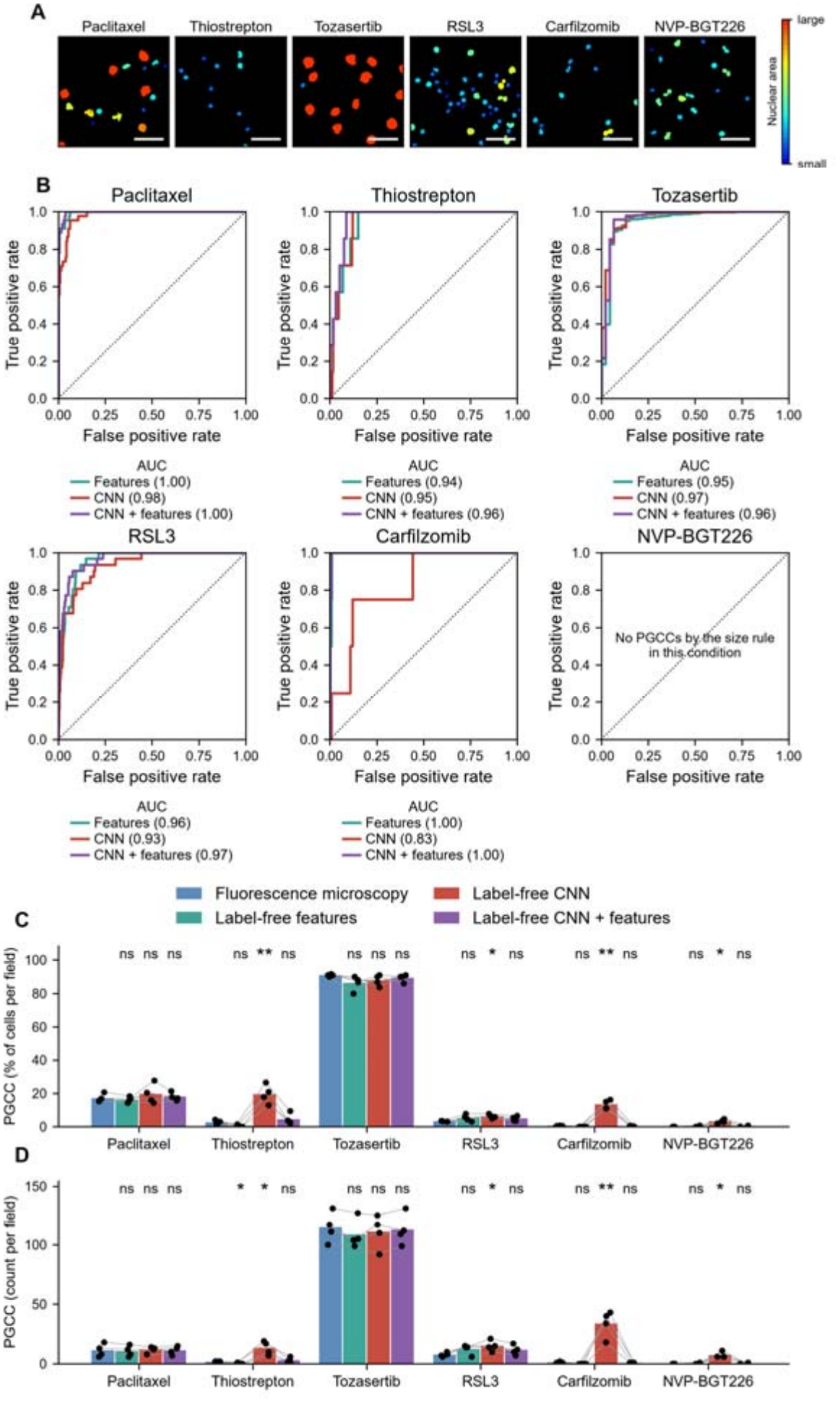
Label-free PGCC classification across unseen drug treatments. Models were applied without retraining to phase-contrast images of MDA-MB-231 cells treated with paclitaxel, thiostrepton, tozasertib, RSL3, carfilzomib, or NVP-BGT226. Fluorescence-based annotations served as reference labels; label-free models used phase-contrast images only. (A) Representative Hoechst images with nuclei pseudo-colored by area (blue, small; red, ≥1,875 px, PGCC threshold). Scale bar: 100 µm. (B) ROC curves for CellProfiler features, CNN, and combined CNN + features models, with AUCs indicated; cells analyzed per treatment are listed in **Table S8**. NVP-BGT226 fields contained no PGCCs and are excluded from ROC analysis. (C) PGCC percentages per field determined by fluorescence and label-free models; n = 4 fields per treatment; cells per field are listed in **Table S9**. (D) PGCC counts per field. Paired t-tests versus fluorescence reference: *p < 0.05, **p < 0.01, ***p < 0.001; ns, not significant; †, zero PGCCs by both methods in every field (exact agreement; no test).

**Figure 4.**
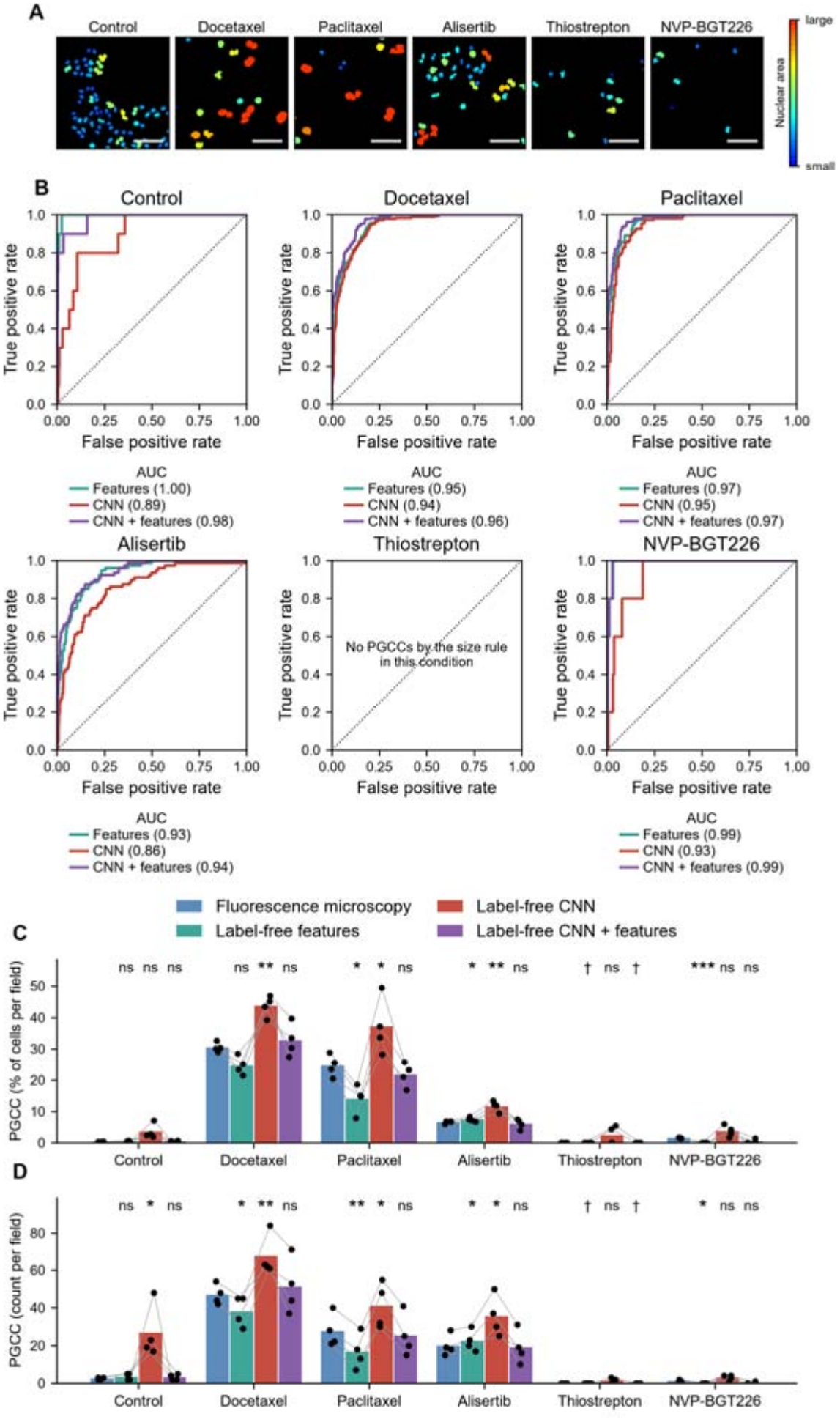
Label-free PGCC classification in an unseen cell line. Models trained on MDA-MB-231 were applied to SUM149 cells treated with vehicle, docetaxel, paclitaxel, alisertib, thiostrepton, or NVP-BGT226, without retraining or threshold adjustment. (A) Representative Hoechst images with nuclei pseudo-colored by area (blue, small; red, ≥1,875 px). Scale bar: 100 µm. (B) ROC curves for feature-based, CNN, and combined CNN + features models. Thiostrepton fields contained no reference PGCCs and were excluded from ROC analysis. Cells analyzed per treatment are listed in **Table S8**. (C) PGCC percentages per field (n = 4 fields per treatment; cells per field in **Table S9**). (D) PGCC counts per field. Colors and statistical annotations as in Fig. 3.

### Recalibration of the Feature-Based Model for Lower-Magnification Images

For 4× images, cells were segmented with Cellpose on native-resolution images, and images and masks were enlarged 2.5-fold to the 10× pixel scale (0.65 µm/pixel) before feature extraction with the same CellProfiler pipeline and feature preparation used at 10×. This interpolation produced smoother images with lower texture measurements, such as contrast and variance, than comparable cells imaged at 10×. Because the logistic regression model uses standardization parameters and regression weights learned from 10× images, these systematic shifts moved cell scores relative to the classification cutoffs; applied unchanged, the 10× feature model did not transfer to 4× (cell-level AUC 0.41 to 0.74 across treatments; **Table S5**). The feature-based model was therefore recalibrated with the same 43 features. Within each treatment, fields 1 to 3 were used exclusively for calibration, and four of the remaining six fields (29,145 cells) were used for evaluation (**Fig. 5**). Using the calibration fields only, the regularization strength (C {0.01, 0.1, 1, 10}) and whether to exclude cell area were selected by three-fold cross-validation grouped by field; all 43 features with C = 1 performed best. The model was then refit on the calibration cells and their size-rule labels determined at 4×, with standardized inputs and balanced class weights. The CNN weight in the combined score was selected on the same calibration fields from {0.5, 0.4, 0.3, 0.2, 0.1, 0} by mean per-treatment AUC; a weight of 0.1 (features 0.9) performed best and was used. The CNN ensemble and all classification cutoffs were unchanged from the 10× model (features 0.722, CNN 0.704); the combined cutoff was count-matched in the same way on the 10× held-out training cells using the 0.1 weight (0.706). No evaluation field was used for calibration or tuning. Because calibration used fluorescence labels, the 4× analysis tests whether the 43 features carry PGCC information after a brief per-magnification recalibration, not whether the 10× feature model transfers unchanged.

**Figure 5.**
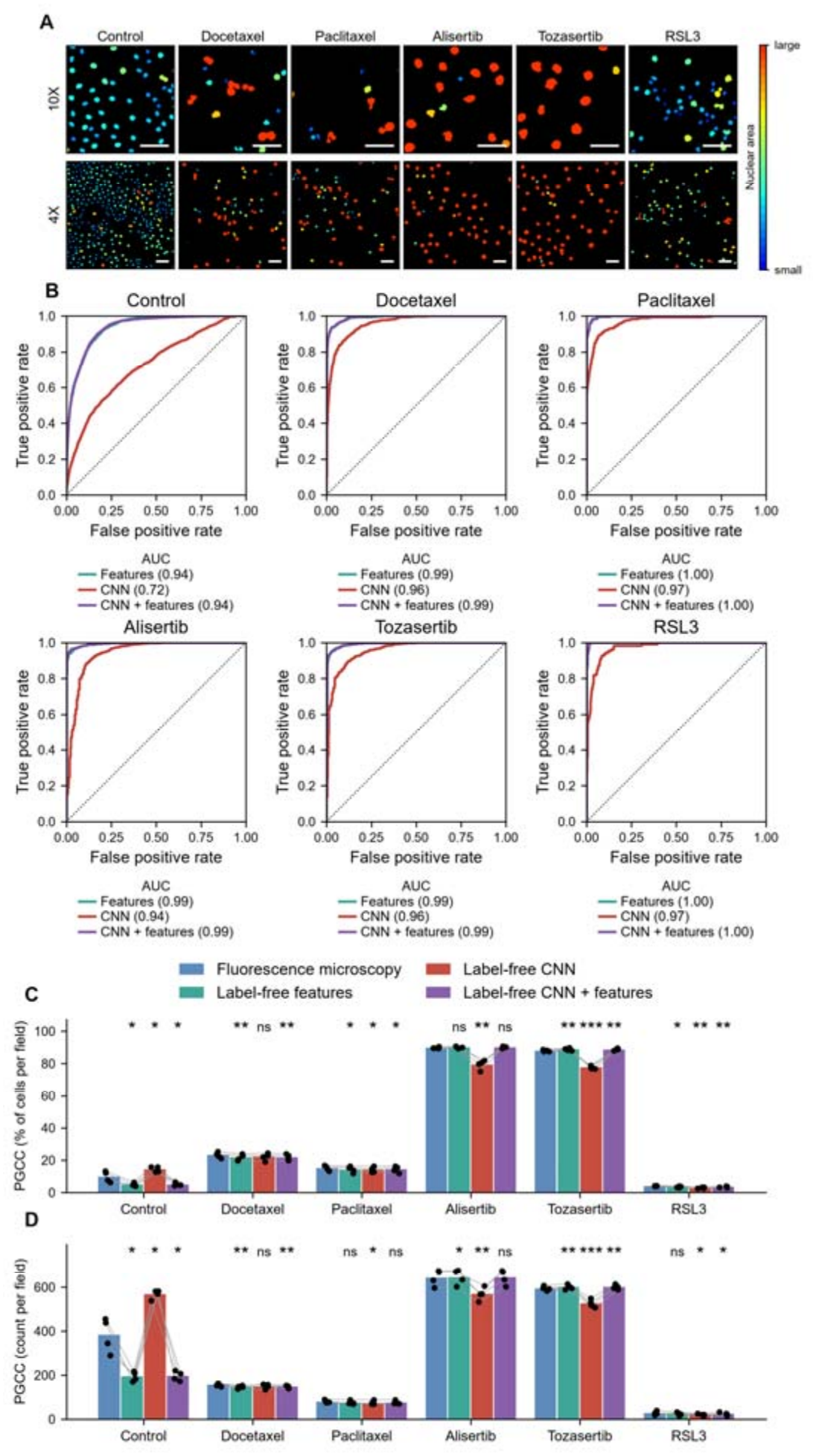
Label-free PGCC classification at 4× magnification. MDA-MB-231 cells treated with vehicle, docetaxel, paclitaxel, alisertib, tozasertib, or RSL3 were imaged at 4×. The 10× CNN and classification thresholds were retained; the feature-based model was recalibrated for prediction. (A) Representative fields of each treatment at 10× (top) and 4× (bottom); each tile shows the same fraction of one field of view, so the 4× tile covers a 2.5-fold wider area. Nuclei pseudo-colored by area (red, ≥1,875 px at 10× scale). Scale bars, 100 µm. (B) ROC curves for the recalibrated feature-based model, CNN, and combined model (CNN weight 0.1, selected on calibration fields). Cells analyzed per treatment are listed in **Table S8.** (C) PGCC percentages per field (n = 4 fields per treatment; cells per field in **Table S9**). (D) PGCC counts per field. Colors and statistical annotations as in Fig. 3.

### Whole-transcriptome sequencing

We extracted RNA from MDA-MB-231 cells, both untreated and treated with 1 μM NVP-BGT226 for 2 days, using the PureLink™ RNA Mini Kit (Invitrogen™, 12183018A). The RNA samples were processed at the UPMC Hillman Cancer Center Cancer Genomics Facility with a KAPA RNA HyperPrep Kit with RiboErase. Each sample population was expected to generate approximately 40 million reads (38×38 base paired end), with two biological replicates conducted. Reads were aligned using Bowtie2 read aligners in Partek, followed by transcriptome assembly and differential expression analysis with DESeq2.^92, 93^

### Transcriptome sequencing analysis

Transcriptomic analyses were performed to investigate the mechanisms underlying BGT226-mediated inhibition of PGCC formation by comparing bulk RNA-seq profiles of BGT226-treated and control MDA-MB-231 cells using pathlinkR (**Fig. 6B**).^94^ For protein–protein interaction network analysis (**Fig. 6C**), differentially expressed genes (DEGs) were mapped to curated human interactions from InnateDB,^95^ retaining only direct interactions between DEGs. Nodes were colored according to the direction of differential expression and sized in proportion to their number of interactions. Pathway enrichment analysis (**Fig. 6D**) was performed separately for upregulated and downregulated DEGs against Reactome pathways^96^ using ReactomePA,^97^ with p values adjusted using the Benjamini–Hochberg method. For pathway network visualization (**Fig. 6E**), pairwise pathway similarity was quantified using the Jaccard index based on shared genes, and pathways with a Jaccard distance ≤ 0.8 were connected.

**Figure 6.**
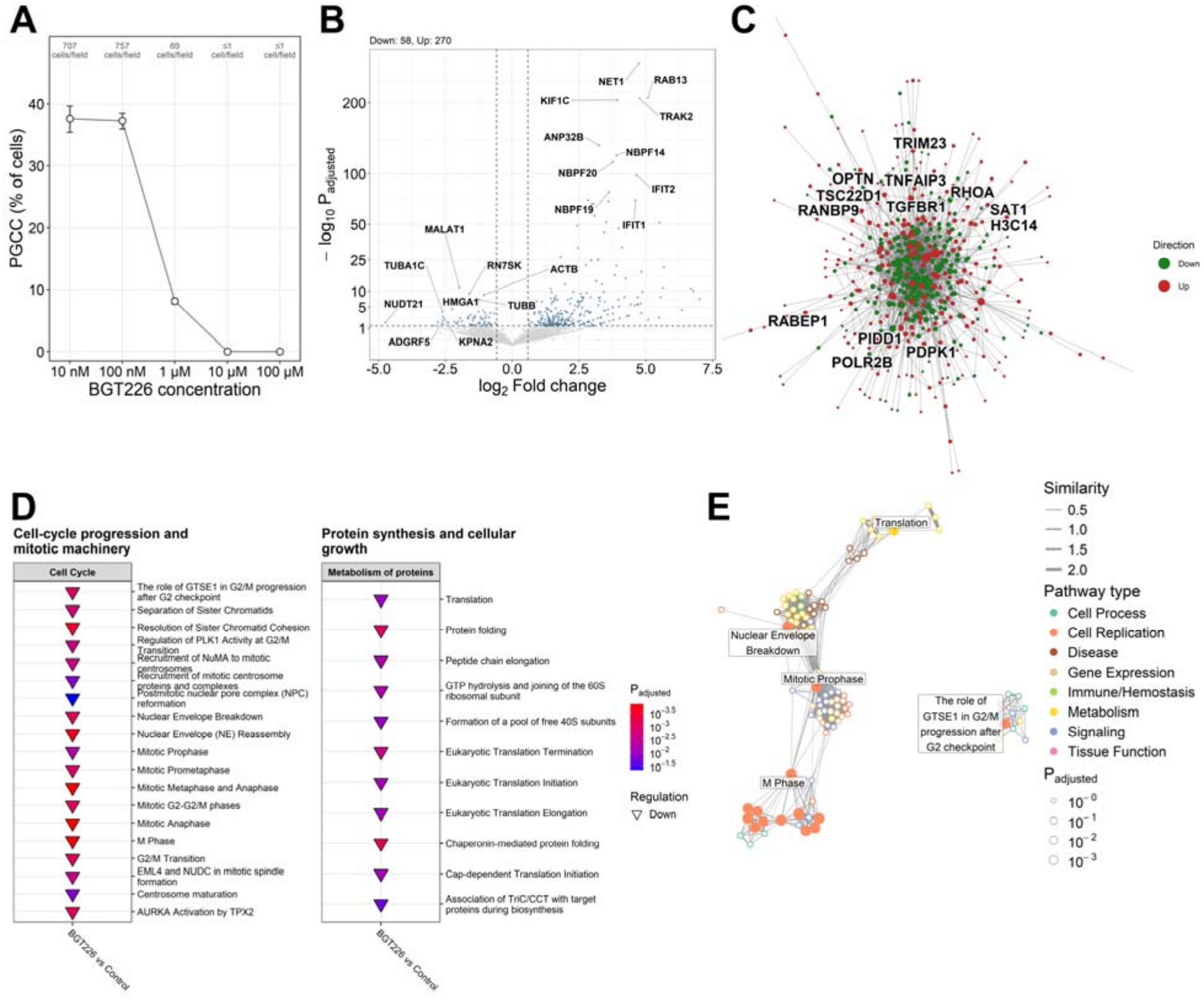
Effects of NVP-BGT226 on PGCCs and gene expression in MDA-MB-231 cells. (A) PGCC percentage after NVP-BGT226 treatment (10 nM–100 µM; mean ± SD, n = 3). (B) Volcano plot of BGT226-treated vs control cells (1 µM, 48 h; n = 2), showing 270 upregulated and 58 downregulated genes (adjusted p < 0.05, |fold change| > 1.5). (C) Protein–protein interaction network of differentially expressed genes (InnateDB; red, up; green, down; node size, number of interactions). (D) Reactome pathways enriched among downregulated genes, grouped into cell-cycle and mitotic machinery (left) and protein synthesis (right); color, Benjamini–Hochberg-adjusted p. (E) Network of enriched pathways; edge width, pathway similarity (1 / Jaccard distance); node size, Bonferroni-adjusted p; unfilled nodes, non-significant related pathways.

### Statistical analysis

For each treatment, four image fields were analyzed, with the same fields used for comparison across all methods. Measurements from each label-free method were compared with the corresponding fluorescence-based measurements using a two-sided paired *t*-test, with the image field as the unit of analysis. In addition to *p* values, the mean paired difference between each label-free method and fluorescence microscopy was calculated with a 95% confidence interval calculated using the *t* distribution with *n* − 1 degrees of freedom. All treatments were included in the paired comparisons; treatments with no PGCCs detected by fluorescence microscopy were excluded only from receiver operating characteristic (ROC) analyses, which require both classes. Where both fluorescence microscopy and a label-free method detected zero PGCCs in every field, agreement was exact and no test statistic is defined; these cases are marked with a dagger (†). Significance levels are indicated as follows: *p < 0.05, **p < 0.01, ***p < 0.001; ns, not significant.

## Results and Discussion

### Label-free detection of PGCCs and non-PGCCs

To predict PGCCs without nuclear staining, we developed a pipeline using phase-contrast images alone (**Fig. 1**). Cells were segmented using Cellpose,^98^ with manual review of 301 cells across three training wells confirming 95.3% accurate delineation (3.3% split, 0% merged) and a 1.4% field-level miss rate. PGCC and non-PGCC labels were assigned using our previously established fluorescence-based method.^60–62^ Debris, non-viable cells, and border-touching cells were excluded. Each cell was extracted as a centered, raw 192 × 192-pixel phase-contrast crop (**Fig. 2A**), with representative examples shown in **Fig. 2B**. Two complementary classifiers were developed: a CNN learned directly from image pixels, while logistic regression classified 43 CellProfiler features (selected as described in **Table S1** and listed in **Table S2**) to provide an interpretable alternative. The two model probabilities were averaged for final predictions.

Combining CNN predictions with CellProfiler features improved PGCC classification compared with either approach alone (AUC 0.994; so **Fig. 2C**). All learned models substantially outperformed cell size alone in distinguishing PGCCs from non-PGCCs. At 90% sensitivity, specificity increased from 0.575 for cell size to 0.970 for the CNN and 0.979 for the feature-based model, reaching 0.985 with the combined approach (**Fig. 2D**). Thus, integration reduced the misclassification of non-PGCCs to 1.5%, compared with 3.0% and 2.1% for the CNN and feature-based models, respectively. This improvement was consistent across different feature classifiers (**Fig. 2E**). Specifically, TabPFN, XGBoost, CatBoost, and LightGBM, when trained on the same 43 features, all improved specificity at 90% sensitivity when combined with the CNN, with every combination outperforming the CNN alone. Although TabPFN achieved the highest performance in combination with the CNN (0.986 vs 0.985 for logistic regression) and performed comparably alone (0.979 for both), its marginal advantage over logistic regression was not statistically significant. We therefore selected logistic regression for the final model based on its comparable predictive performance, simpler structure, and greater reproducibility without hyperparameter tuning or stochastic training. Collectively, these results demonstrate that integrating complementary morphological features with image-based deep learning consistently enhances PGCC classification. Models were trained using three treatment conditions (control, docetaxel, and alisertib) from two independent experiments; adding paclitaxel-treated cells did not significantly improve performance (**Table S6**).

We ranked the 43 features by individual discriminative area under the curve (AUC) and direction of change (**Fig. 2F**). PGCCs exhibited higher cell area, texture correlation and uniformity, and granularity, but lower edge intensity, difference entropy, and texture variance. These patterns are consistent with PGCC morphology, in which thinly spread cytoplasm produces weak, relatively homogeneous phase contrast at the cell boundary, unlike the bright halo of smaller, rounded cells (**Fig. 2B**). Cell area ranked highest (AUC ≈ 0.91), as expected given the giant-size PGCC definition. However, size alone was insufficient (**Fig. 2D**). Importantly, excluding cell area still yielded an AUC of 0.970 and 0.933 specificity at 90% sensitivity, substantially outperforming size alone, although remaining below the full feature model (AUC 0.990; **Table S7**). These results demonstrate that additional morphological features capture substantial PGCC-discriminative information beyond cell size.

Current fluorescence-based PGCC detection requires three imaging channels (live, dead, and Hoechst), multiple autofocus steps, and filter switching, resulting in ∼6 s imaging time per well. In contrast, single-channel label-free phase-contrast imaging with one autofocus step is expected to reduce imaging time to 10-fold improvement), eliminate staining-related experimental variability, and avoid the cost of staining reagents. Thus, our label-free approach offers a faster, more reproducible, cost-effective, and scalable alternative for high-throughput PGCC screening.

### Generalizability of PGCC Prediction to Unseen Compounds

Having established accurate PGCC and non-PGCC classification within the training dataset, we next evaluated the model’s generalizability to compounds not included during training. Representative nuclear size pseudo-color maps, with red and blue indicating larger and smaller nuclei, respectively, are shown in **Fig. 3A**. We first tested paclitaxel, a taxane related to docetaxel in the training dataset, and tozasertib, an Aurora kinase inhibitor related to alisertib. All three label-free approaches, feature-based, CNN-based, and their combination, accurately classified PGCCs under both treatment conditions (**Fig. 3B–D**). Notably, the combined model achieved AUCs of 1.00 for paclitaxel and 0.96 for tozasertib, demonstrating robust performance on compounds with related, but distinct, pharmacological properties from those represented during training.

We further challenged the models with compounds acting through distinct mechanisms of action, including thiostrepton,^99^ a FOXM1 inhibitor, RSL3,^100, 101^ a ferroptosis inducer, and carfilzomib, a proteasome inhibitor, all of which have been implicated in PGCC suppression.^60^ Despite the distinct mechanisms of these compounds and their absence from the training dataset, the models maintained high predictive performance, with AUCs of 0.96–1.00 (**Fig. 3B–D**). These results suggest that cell morphology associated with PGCC suppression is not limited to specific drug-induced phenotypes but may reflect shared cellular characteristics associated with PGCC abundance, enabling the models to generalize across diverse pharmacological perturbations. PGCC proportions quantified by the combined model and by the feature-based model did not differ significantly from those measured by fluorescence microscopy in any treatment condition (**Fig. 3C**). In contrast, the CNN alone overestimated PGCC proportions in conditions with few PGCCs (thiostrepton, RSL3, carfilzomib and BGT226) and combining it with morphological features corrected this bias. This cross-mechanism generalizability enables the models to prioritize novel PGCC-targeting compounds without retraining for each drug or mechanism of action.

Using this approach, we identified BGT226, a dual PI3K/mTOR inhibitor,^102, 103^ as a promising hit that reduced cell numbers by approximately 65% in MDA-MB-231 cells and 90% in SUM149 cells without significantly increasing PGCC formation. Our label-free assay quantifies overall cell inhibition while detecting treatment-induced, potentially resistant PGCCs, enabling identification of compounds that suppress tumor cell survival without promoting PGCC formation. Collectively, these findings establish label-free morphological features as predictors of PGCCs across diverse drug perturbations, facilitating the prioritization of promising anti-tumor agents.

### Cross-Cell-Line Generalizability of Label-Free PGCC Prediction

To further evaluate the model’s generalizability across cell lines, we applied the model trained exclusively on MDA-MB-231 cells to SUM149, a cell line entirely excluded from model training and threshold optimization. The classification thresholds were fixed using the MDA-MB-231 training data without any adjustment for SUM149. Following treatment with docetaxel, paclitaxel, or alisertib, SUM149 cells exhibited reduced cell numbers accompanied by increased PGCC proportions, consistent with the responses observed in MDA-MB-231 cells (**Fig. 4A**). Notably, PGCC induction by docetaxel and paclitaxel was substantially more pronounced than that by alisertib in SUM149, indicating differential sensitivity to PGCC-inducing treatments across cell lines. In contrast, thiostrepton and BGT226 reduced cell numbers without increasing PGCC abundance, further distinguishing cytotoxic effects from PGCC induction. The feature-based model achieved AUCs of 0.93–1.00, the CNN model achieved 0.86–0.95, and the combined model achieved 0.94–0.99 (**Fig. 4B**). Adding the CNN to the feature model further improved classification in this unseen cell line: across all SUM149 cells, specificity at 90% sensitivity increased from 0.935 to 0.959 (**Table S3**), corresponding to approximately 24 fewer false-positive calls per 1,000 non-PGCCs. Importantly, PGCC proportions and numbers quantified by label-free combined model were not significantly different from those measured by conventional fluorescence microscopy across treatment conditions (**Fig. 4C,D**). Collectively, these findings demonstrate that the model can generalize across cell lines without retraining or cell-line-specific threshold adjustment, while accurately capturing both strong and weak PGCC-inducing responses. The concordance with fluorescence microscopy further supports the reliability of label-free quantification. Notably, successful classification of both PGCC-enriched and PGCC-suppressed conditions suggests that the model can distinguish diverse treatment-associated phenotypes, supporting its utility for screening across heterogeneous cancer cell populations.

### Transferability of the PGCC Prediction Model Across Imaging Magnifications

To further evaluate the transferability of our PGCC prediction model across imaging settings, we investigated whether a model trained on 10× images could be adapted to analyze images acquired at 4× magnification (**Fig. 5A**). Because 4× images were enlarged 2.5-fold to match the pixel dimensions of 10× images, interpolation altered local image contrast, edges, and texture without recovering the spatial details captured at higher magnification. These changes introduced a domain shift from the native 10× images used for CNN training, reducing classification performance (**Fig. 5B**). Quantitative morphological features were also affected because differences in spatial resolution and cellular appearance influence cell contrast, brightness, and texture measurements. Therefore, we recalibrated the feature-based model using three image fields each from control-, docetaxel-, and alisertib-treated cells to account for magnification-dependent differences in image characteristics and feature distributions. The recalibrated combined model accurately distinguished PGCCs from non-PGCCs in independent 4× evaluation fields from these three conditions (AUC = 0.94–0.99). Importantly, the model also maintained high performance in paclitaxel-, tozasertib-, and RSL3-treated cells, none of which were included in recalibration (AUC = 0.99–1.00; **Fig. 5B; Table S5**). The per-field PGCC percentages and counts predicted by the combined model closely tracked those determined by fluorescence microscopy (**Fig. 5C,D**). However, given the low variability between fields, even small differences reached statistical significance for some comparisons. These results indicate that, with a brief recalibration of the feature model and no change to the CNN, the platform transfers across imaging magnifications and treatment conditions, suggesting that its predictions rely on shared morphological characteristics of PGCCs rather than on a specific imaging scale or drug-induced phenotype. Lower-magnification imaging provides a substantially larger field of view, covering approximately 6.25-fold more area per image than 10× imaging under the same camera configuration (**Fig. 5A**). This could substantially reduce image acquisition time and increase the number of cells analyzed per experiment, making 4× imaging particularly attractive for large-scale drug screening. Together, these findings support the scalability of our AI-based label-free phenotyping pipeline for high-throughput screening across diverse imaging settings.

### Preliminary mechanistic interpretation of NVP-BGT226-mediated PGCC elimination

Building on the prior screening experiments,^62^ we further evaluated BGT226 against pre-established PGCCs induced by 1 µM paclitaxel. Notably, BGT226 selectively inhibited PGCCs to reduce PGCC portions (**Fig. 6A**). BGT226 regulates PI3K/AKT/mTOR pathway, which is frequently dysregulated in cancer and plays critical roles in cell growth, metabolism, protein synthesis, and survival. Although mTOR inhibitors, including rapamycin, everolimus, and temsirolimus, have demonstrated clinical efficacy, their selective targeting of mTORC1 may leave upstream PI3K and mTORC2 signaling intact. BGT226, a dual PI3K/mTOR inhibitor, was developed to achieve broader pathway suppression and potentially overcome compensatory signaling associated with selective mTOR inhibition. Preclinical studies have demonstrated its antitumor activity across multiple cancer models, including head and neck, pancreatic, hepatocellular, and hematologic malignancies. ^102, 103^ A phase I clinical study also evaluated its safety, pharmacokinetics, and preliminary antitumor activity in patients with advanced solid tumors.^104^ Nevertheless, its potential to target PGCCs has not been established. Our phenotypic experiments identified BGT226 as a potential anti-PGCC inhibitor, revealing a previously unexplored application of this dual PI3K/mTOR inhibitor in targeting this distinctive polyploid cancer cell population.

To gain preliminary insight into the molecular processes associated with this activity, we performed RNA sequencing following BGT226 treatment and conducted network and pathway enrichment analysis (**Fig. 6B-E**). Two particularly relevant biological themes emerged: cell-cycle regulation and protein synthesis (**Fig. 6D**). Multiple enriched pathways were associated with G2/M transition, AURKA activation by TPX2, PLK1 regulation, mitotic progression, chromosome segregation, and nuclear envelope reorganization (**Fig. 6D,E**).^105^ These processes collectively govern mitotic fidelity and completion. Consistent with these findings, BGT226 treatment altered the expression of several genes involved in mitotic and cytoskeletal regulation (**Fig. 6C**), including downregulation of TUBA1C and TUBB, which encode microtubule components, as well as KPNA2 and HMGA1, which contribute to nuclear transport and chromatin-associated regulation, respectively. Changes in NET1, ACTB, and KIF1C further suggest remodeling of cytoskeletal organization and intracellular transport.^106^ Because PGCCs can arise through abnormal mitotic progression, prolonged mitotic arrest, and mitotic slippage, these transcriptional changes suggest that perturbation of mitotic machinery may contribute to BGT226’s efficacy. Although the transcriptome analysis does not establish causal relationship of individual mitotic regulators, they support a potential link between altered mitotic control and suppression of polyploidization by BGT226.

A second potentially important mechanism involves suppression of protein synthesis and cellular growth through mTOR inhibition.^107, 108^ Enriched pathways included cap-dependent translation initiation, eukaryotic translation initiation and elongation, peptide chain elongation, and protein folding. At the gene level, downregulation of NUDT21, a regulator of pre-mRNA cleavage and alternative polyadenylation,^109^ together with MALAT1^110^ and RN7SK,^111^ suggests additional changes in RNA processing and post-transcriptional regulation. Although these genes are not direct components of the translational machinery, their altered expression may reflect broader changes in gene-expression control. Given that mTORC1 regulates protein synthesis primarily through S6 kinase and 4E-BP1, BGT226-mediated pathway inhibition could restrict the biosynthetic capacity required to maintain enlarged PGCCs. Thus, BGT226 may exert anti-PGCC effects through complementary mechanisms: perturbing mitotic processes associated with polyploidization while limiting the biosynthetic capacity needed to sustain the enlarged cellular state.

### Conclusion

This study establishes a scalable, deep learning–enabled label-free platform for identifying polyploid giant cancer cells (PGCCs), a potentially important cell state associated with therapeutic resistance and tumor recurrence in breast cancer. By integrating CNN-based image classification with interpretable morphological features, our approach achieved highly accurate PGCC classification, with improved performance through multimodal integration. The combined model outperformed individual features, indicating that PGCC-associated morphological signatures extend beyond cell size and encompass additional textural and morphological characteristics. Importantly, the model demonstrated strong generalizability across unseen drug treatments, an independent cell line, and different imaging magnifications, without requiring cell-line-specific threshold adjustment. Its predictions were highly concordant with conventional fluorescence microscopy, supporting the reliability of label-free PGCC quantification while eliminating staining requirements. Furthermore, adapting the model to 4× imaging provides a substantial throughput advantage, enabling analysis of larger cell populations and facilitating its application to large-scale drug screening. Leveraging this platform, we tested BGT226 as a candidate anti-PGCC agent capable of selectively eliminating pre-established PGCCs. Transcriptomic analyses further implicated mitotic regulation, cytoskeletal remodeling, and protein synthesis as potentially relevant processes underlying its activity, providing preliminary mechanistic insights into PGCC suppression. Although further mechanistic validation and testing in more diverse biological models are needed in future studies, these findings establish a foundation for integrating label-free morphological profiling with phenotypic drug discovery. Collectively, our approach offers a robust, scalable, and cost-effective strategy for identifying PGCC-targeting therapies and may facilitate the development of novel therapeutic approaches to overcome polyploidy-associated treatment resistance in TNBC.

## Supporting information

The Supporting Information provides detailed methodologies for cell culture, image acquisition, feature selection, and method comparisons, as well as Supplementary Tables S1–S9 detailing model optimization and performance.

## Author contributions

Drug screening and cell biology experiments were performed by Pei-Ru Lin, Hsiao-Chun Chen, and Yuan Zhang. Software for fluorescence-based PGCC detection was developed by Yushu Ma. RNA-Seq experiment was performed by Yu-Chih Chen. Sequencing read alignment and data analysis were performed by Hsi-Chun Wang and Yu-Chih Chen. Label-free detection of PGCCs was developed by Hsi-Chun Wang, Kexin Sun, and Will Ye. Yu-Chih Chen supervised the study. Hsi-Chun Wang and Yu-Chih Chen wrote the manuscript. All authors discussed the results, commented on the manuscript, and approved the final manuscript.

## Acknowledgements

This study was generously funded by start-up support from the UPMC Hillman Cancer Center, and the US National Institutes of Health grants P30CA047904, P50CA272218, R21CA293424, and R21CA302562. This research was supported in part by the University of Pittsburgh Center for Research Computing (NIH S10OD028483), through the resources provided.

## Declaration of generative AI in scientific writing

The authors utilized ChatGPT (version 5) to enhance the readability and language of this work. Following its use, the authors thoroughly reviewed and edited the content as necessary and took full responsibility for the content of the publication.

---

**Table of Contents.**
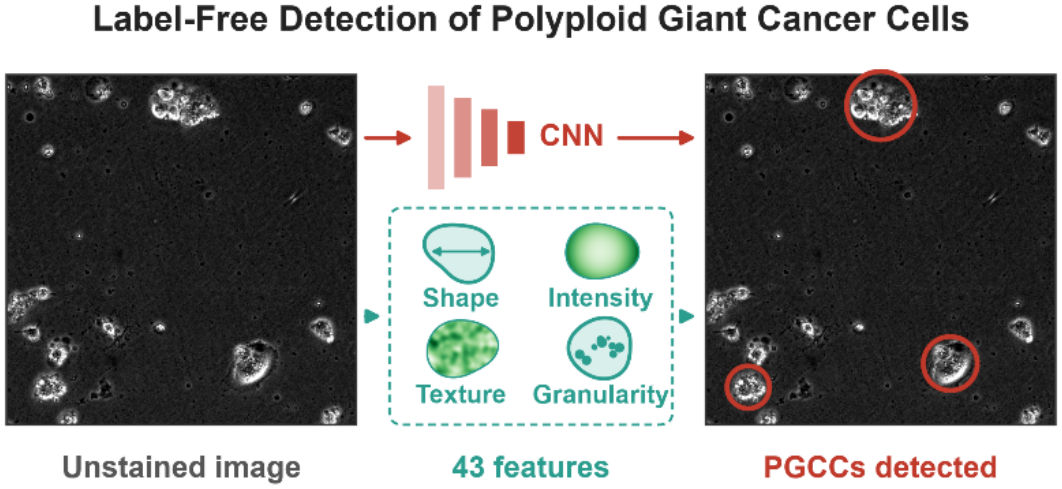

## References

1. Sung, H.; Ferlay, J.; Siegel, R. L.; Laversanne, M.; Soerjomataram, I.; Jemal, A.; Bray, F., Global Cancer Statistics 2020: GLOBOCAN Estimates of Incidence and Mortality Worldwide for 36 Cancers in 185 Countries. CA Cancer J Clin 2021, 71 (3), 209–249.

2. Bai, R.; Chen, N.; Li, L.; Du, N.; Bai, L.; Lv, Z.; Tian, H.; Cui, J., Mechanisms of Cancer Resistance to Immunotherapy. Front Oncol 2020, 10, 1290.

3. Osborne, C. K.; Schiff, R., Mechanisms of endocrine resistance in breast cancer. Annu Rev Med 2011, 62, 233–47.

4. Macosko, E. Z.; Basu, A.; Satija, R.; Nemesh, J.; Shekhar, K.; Goldman, M.; Tirosh, I.; Bialas, A. R.; Kamitaki, N.; Martersteck, E. M.; Trombetta, J. J.; Weitz, D. A.; Sanes, J. R.; Shalek, A. K.; Regev, A.; McCarroll, S. A., Highly Parallel Genome-wide Expression Profiling of Individual Cells Using Nanoliter Droplets. Cell 2015, 161 (5), 1202–1214.

5. Gierahn, T. M.; Wadsworth, M. H., 2nd; Hughes, T. K.; Bryson, B. D.; Butler, A.; Satija, R.; Fortune, S.; Love, J. C.; Shalek, A. K., Seq-Well: portable, low-cost RNA sequencing of single cells at high throughput. Nat Methods 2017, 14 (4), 395–398.

6. Cheng, Y. H.; Chen, Y. C.; Lin, E.; Brien, R.; Jung, S.; Chen, Y. T.; Lee, W.; Hao, Z.; Sahoo, S.; Min Kang, H.; Cong, J.; Burness, M.; Nagrath, S.; M, S. W.; Yoon, E., Hydro-Seq enables contamination-free high-throughput single-cell RNA-sequencing for circulating tumor cells. Nat Commun 2019, 10 (1), 2163.

7. Marra, A.; Trapani, D.; Viale, G.; Criscitiello, C.; Curigliano, G., Practical classification of triple-negative breast cancer: intratumoral heterogeneity, mechanisms of drug resistance, and novel therapies. NPJ Breast Cancer 2020, 6, 54.

8. So, J. Y.; Ohm, J.; Lipkowitz, S.; Yang, L., Triple negative breast cancer (TNBC): Non-genetic tumor heterogeneity and immune microenvironment: Emerging treatment options. Pharmacol Ther 2022, 237, 108253.

9. Erin, N.; Grahovac, J.; Brozovic, A.; Efferth, T., Tumor microenvironment and epithelial mesenchymal transition as targets to overcome tumor multidrug resistance. Drug Resist Updat 2020, 53, 100715.

10. Xu, X.; Zhang, L.; He, X.; Zhang, P.; Sun, C.; Xu, X.; Lu, Y.; Li, F., TGF-beta plays a vital role in triple-negative breast cancer (TNBC) drug-resistance through regulating stemness, EMT and apoptosis. Biochem Biophys Res Commun 2018, 502 (1), 160–165.

11. Dean, M.; Fojo, T.; Bates, S., Tumour stem cells and drug resistance. Nat Rev Cancer 2005, 5 (4), 275–84.

12. Cazet, A. S.; Hui, M. N.; Elsworth, B. L.; Wu, S. Z.; Roden, D.; Chan, C. L.; Skhinas, J. N.; Collot, R.; Yang, J.; Harvey, K.; Johan, M. Z.; Cooper, C.; Nair, R.; Herrmann, D.; McFarland, A.; Deng, N.; Ruiz-Borrego, M.; Rojo, F.; Trigo, J. M.; Bezares, S.; Caballero, R.; Lim, E.; Timpson, P.; O’Toole, S.; Watkins, D. N.; Cox, T. R.; Samuel, M. S.; Martin, M.; Swarbrick, A., Targeting stromal remodeling and cancer stem cell plasticity overcomes chemoresistance in triple negative breast cancer. Nat Commun 2018, 9 (1), 2897.

13. Nanda, R.; Chow, L. Q.; Dees, E. C.; Berger, R.; Gupta, S.; Geva, R.; Pusztai, L.; Pathiraja, K.; Aktan, G.; Cheng, J. D.; Karantza, V.; Buisseret, L., Pembrolizumab in Patients With Advanced Triple-Negative Breast Cancer: Phase Ib KEYNOTE-012 Study. J Clin Oncol 2016, 34 (21), 2460–7.

14. Cortes, J.; Rugo, H. S.; Cescon, D. W.; Im, S. A.; Yusof, M. M.; Gallardo, C.; Lipatov, O.; Barrios, C. H.; Perez-Garcia, J.; Iwata, H.; Masuda, N.; Torregroza Otero, M.; Gokmen, E.; Loi, S.; Guo, Z.; Zhou, X.; Karantza, V.; Pan, W.; Schmid, P.; Investigators, K.-. Pembrolizumab plus Chemotherapy in Advanced Triple-Negative Breast Cancer. N Engl J Med 2022, 387 (3), 217–226.

15. Bardia, A.; Hurvitz, S. A.; Tolaney, S. M.; Loirat, D.; Punie, K.; Oliveira, M.; Brufsky, A.; Sardesai, S. D.; Kalinsky, K.; Zelnak, A. B.; Weaver, R.; Traina, T.; Dalenc, F.; Aftimos, P.; Lynce, F.; Diab, S.; Cortes, J.; O’Shaughnessy, J.; Dieras, V.; Ferrario, C.; Schmid, P.; Carey, L. A.; Gianni, L.; Piccart, M. J.; Loibl, S.; Goldenberg, D. M.; Hong, Q.; Olivo, M. S.; Itri, L. M.; Rugo, H. S.; Investigators, A. C. T., Sacituzumab Govitecan in Metastatic Triple-Negative Breast Cancer. N Engl J Med 2021, 384 (16), 1529–1541.

16. O’Malley, D. M.; Krivak, T. C.; Kabil, N.; Munley, J.; Moore, K. N., PARP Inhibitors in Ovarian Cancer: A Review. Target Oncol 2023, 18 (4), 471–503.

17. Mirza, M. R.; Monk, B. J.; Herrstedt, J.; Oza, A. M.; Mahner, S.; Redondo, A.; Fabbro, M.; Ledermann, J. A.; Lorusso, D.; Vergote, I.; Ben-Baruch, N. E.; Marth, C.; Madry, R.; Christensen, R. D.; Berek, J. S.; Dorum, A.; Tinker, A. V.; du Bois, A.; Gonzalez-Martin, A.; Follana, P.; Benigno, B.; Rosenberg, P.; Gilbert, L.; Rimel, B. J.; Buscema, J.; Balser, J. P.; Agarwal, S.; Matulonis, U. A.; Investigators, E.-O. N., Niraparib Maintenance Therapy in Platinum-Sensitive, Recurrent Ovarian Cancer. N Engl J Med 2016, 375 (22), 2154–2164.

18. Poveda, A.; Floquet, A.; Ledermann, J. A.; Asher, R.; Penson, R. T.; Oza, A. M.; Korach, J.; Huzarski, T.; Pignata, S.; Friedlander, M.; Baldoni, A.; Park-Simon, T. W.; Tamura, K.; Sonke, G. S.; Lisyanskaya, A.; Kim, J. H.; Filho, E. A.; Milenkova, T.; Lowe, E. S.; Rowe, P.; Vergote, I.; Pujade-Lauraine, E.; investigators, S. O. E.-O., Olaparib tablets as maintenance therapy in patients with platinum-sensitive relapsed ovarian cancer and a BRCA1/2 mutation (SOLO2/ENGOT-Ov21): a final analysis of a double-blind, randomised, placebo-controlled, phase 3 trial. Lancet Oncol 2021, 22 (5), 620–631.

19. Gelmon, K. A.; Tischkowitz, M.; Mackay, H.; Swenerton, K.; Robidoux, A.; Tonkin, K.; Hirte, H.; Huntsman, D.; Clemons, M.; Gilks, B.; Yerushalmi, R.; Macpherson, E.; Carmichael, J.; Oza, A., Olaparib in patients with recurrent high-grade serous or poorly differentiated ovarian carcinoma or triple-negative breast cancer: a phase 2, multicentre, open-label, non-randomised study. Lancet Oncol 2011, 12 (9), 852–61.

20. Coleman, R. L.; Oza, A. M.; Lorusso, D.; Aghajanian, C.; Oaknin, A.; Dean, A.; Colombo, N.; Weberpals, J. I.; Clamp, A.; Scambia, G.; Leary, A.; Holloway, R. W.; Gancedo, M. A.; Fong, P. C.; Goh, J. C.; O’Malley, D. M.; Armstrong, D. K.; Garcia-Donas, J.; Swisher, E. M.; Floquet, A.; Konecny, G. E.; McNeish, I. A.; Scott, C. L.; Cameron, T.; Maloney, L.; Isaacson, J.; Goble, S.; Grace, C.; Harding, T. C.; Raponi, M.; Sun, J.; Lin, K. K.; Giordano, H.; Ledermann, J. A.; investigators, A., Rucaparib maintenance treatment for recurrent ovarian carcinoma after response to platinum therapy (ARIEL3): a randomised, double-blind, placebo-controlled, phase 3 trial. Lancet 2017, 390 (10106), 1949–1961.

21. Lord, C. J.; Ashworth, A., PARP inhibitors: Synthetic lethality in the clinic. Science 2017, 355 (6330), 1152–1158.

22. Rottenberg, S.; Jaspers, J. E.; Kersbergen, A.; van der Burg, E.; Nygren, A. O.; Zander, S. A.; Derksen, P. W.; de Bruin, M.; Zevenhoven, J.; Lau, A.; Boulter, R.; Cranston, A.; O’Connor, M. J.; Martin, N. M.; Borst, P.; Jonkers, J., High sensitivity of BRCA1-deficient mammary tumors to the PARP inhibitor AZD2281 alone and in combination with platinum drugs. Proc Natl Acad Sci U S A 2008, 105 (44), 17079–84.

23. Pettitt, S. J.; Krastev, D. B.; Brandsma, I.; Drean, A.; Song, F.; Aleksandrov, R.; Harrell, M. I.; Menon, M.; Brough, R.; Campbell, J.; Frankum, J.; Ranes, M.; Pemberton, H. N.; Rafiq, R.; Fenwick, K.; Swain, A.; Guettler, S.; Lee, J. M.; Swisher, E. M.; Stoynov, S.; Yusa, K.; Ashworth, A.; Lord, C. J., Genome-wide and high-density CRISPR-Cas9 screens identify point mutations in PARP1 causing PARP inhibitor resistance. Nat Commun 2018, 9 (1), 1849.

24. Ray Chaudhuri, A.; Callen, E.; Ding, X.; Gogola, E.; Duarte, A. A.; Lee, J. E.; Wong, N.; Lafarga, V.; Calvo, J. A.; Panzarino, N. J.; John, S.; Day, A.; Crespo, A. V.; Shen, B.; Starnes, L. M.; de Ruiter, J. R.; Daniel, J. A.; Konstantinopoulos, P. A.; Cortez, D.; Cantor, S. B.; Fernandez-Capetillo, O.; Ge, K.; Jonkers, J.; Rottenberg, S.; Sharan, S. K.; Nussenzweig, A., Replication fork stability confers chemoresistance in BRCA-deficient cells. Nature 2016, 535 (7612), 382–7.

25. Konstantinopoulos, P. A.; Ceccaldi, R.; Shapiro, G. I.; D’Andrea, A. D., Homologous Recombination Deficiency: Exploiting the Fundamental Vulnerability of Ovarian Cancer. Cancer Discov 2015, 5 (11), 1137–54.

26. Saini, G.; Joshi, S.; Garlapati, C.; Li, H.; Kong, J.; Krishnamurthy, J.; Reid, M. D.; Aneja, R., Polyploid giant cancer cell characterization: New frontiers in predicting response to chemotherapy in breast cancer. Semin Cancer Biol 2022, 81, 220–231.

27. Fei, F.; Zhang, D.; Yang, Z.; Wang, S.; Wang, X.; Wu, Z.; Wu, Q.; Zhang, S., The number of polyploid giant cancer cells and epithelial-mesenchymal transition-related proteins are associated with invasion and metastasis in human breast cancer. J Exp Clin Cancer Res 2015, 34, 158.

28. Wang, X.; Zheng, M.; Fei, F.; Li, C.; Du, J.; Liu, K.; Li, Y.; Zhang, S., EMT-related protein expression in polyploid giant cancer cells and their daughter cells with different passages after triptolide treatment. Med Oncol 2019, 36 (9), 82.

29. Quinton, R. J.; DiDomizio, A.; Vittoria, M. A.; Kotynkova, K.; Ticas, C. J.; Patel, S.; Koga, Y.; Vakhshoorzadeh, J.; Hermance, N.; Kuroda, T. S.; Parulekar, N.; Taylor, A. M.; Manning, A. L.; Campbell, J. D.; Ganem, N. J., Whole-genome doubling confers unique genetic vulnerabilities on tumour cells. Nature 2021, 590 (7846), 492–497.

30. Lambuta, R. A.; Nanni, L.; Liu, Y.; Diaz-Miyar, J.; Iyer, A.; Tavernari, D.; Katanayeva, N.; Ciriello, G.; Oricchio, E., Whole-genome doubling drives oncogenic loss of chromatin segregation. Nature 2023, 615 (7954), 925–933.

31. Yang, S. Y. C.; Pugh, T. J.; Oza, A. M., Double Trouble: Whole-Genome Doubling Distinguishes Early from Late Ovarian Cancer. Clin Cancer Res 2022, 28 (13), 2730–2732.

32. Quinton, R. J.; DiDomizio, A.; Vittoria, M. A.; Kotynkova, K.; Ticas, C. J.; Patel, S.; Koga, Y.; Vakhshoorzadeh, J.; Hermance, N.; Kuroda, T. S.; Parulekar, N.; Taylor, A. M.; Manning, A. L.; Campbell, J. D.; Ganem, N. J., Publisher Correction: Whole-genome doubling confers unique genetic vulnerabilities on tumour cells. Nature 2021, 593 (7860), E15.

33. Comai, L., The advantages and disadvantages of being polyploid. Nat Rev Genet 2005, 6 (11), 836–46.

34. Puig, P. E.; Guilly, M. N.; Bouchot, A.; Droin, N.; Cathelin, D.; Bouyer, F.; Favier, L.; Ghiringhelli, F.; Kroemer, G.; Solary, E.; Martin, F.; Chauffert, B., Tumor cells can escape DNA-damaging cisplatin through DNA endoreduplication and reversible polyploidy. Cell Biol Int 2008, 32 (9), 1031–43.

35. Lens, S. M. A.; Medema, R. H., Cytokinesis defects and cancer. Nat Rev Cancer 2019, 19 (1), 32–45.

36. Wu, C. H.; Hsieh, C. S.; Chang, Y. C.; Huang, C. C.; Yeh, H. T.; Hou, M. F.; Chung, Y. C.; Tu, S. H.; Chang, K. J.; Chattopadhyay, A.; Lai, L. C.; Lu, T. P.; Li, Y. H.; Tsai, M. H.; Chuang, E. Y., Differential whole-genome doubling and homologous recombination deficiencies across breast cancer subtypes from the Taiwanese population. Commun Biol 2021, 4 (1), 1052.

37. Lopez, S.; Lim, E. L.; Horswell, S.; Haase, K.; Huebner, A.; Dietzen, M.; Mourikis, T. P.; Watkins, T. B. K.; Rowan, A.; Dewhurst, S. M.; Birkbak, N. J.; Wilson, G. A.; Van Loo, P.; Jamal-Hanjani, M.; Consortium, T. R.; Swanton, C.; McGranahan, N., Interplay between whole-genome doubling and the accumulation of deleterious alterations in cancer evolution. Nat Genet 2020, 52 (3), 283–293.

38. Bielski, C. M.; Zehir, A.; Penson, A. V.; Donoghue, M. T. A.; Chatila, W.; Armenia, J.; Chang, M. T.; Schram, A. M.; Jonsson, P.; Bandlamudi, C.; Razavi, P.; Iyer, G.; Robson, M. E.; Stadler, Z. K.; Schultz, N.; Baselga, J.; Solit, D. B.; Hyman, D. M.; Berger, M. F.; Taylor, B. S., Genome doubling shapes the evolution and prognosis of advanced cancers. Nat Genet 2018, 50 (8), 1189–1195.

39. Zack, T. I.; Schumacher, S. E.; Carter, S. L.; Cherniack, A. D.; Saksena, G.; Tabak, B.; Lawrence, M. S.; Zhsng, C. Z.; Wala, J.; Mermel, C. H.; Sougnez, C.; Gabriel, S. B.; Hernandez, B.; Shen, H.; Laird, P. W.; Getz, G.; Meyerson, M.; Beroukhim, R., Pan-cancer patterns of somatic copy number alteration. Nat Genet 2013, 45 (10), 1134–40.

40. Carter, S. L.; Cibulskis, K.; Helman, E.; McKenna, A.; Shen, H.; Zack, T.; Laird, P. W.; Onofrio, R. C.; Winckler, W.; Weir, B. A.; Beroukhim, R.; Pellman, D.; Levine, D. A.; Lander, E. S.; Meyerson, M.; Getz, G., Absolute quantification of somatic DNA alterations in human cancer. Nat Biotechnol 2012, 30 (5), 413–21.

41. Ogden, A.; Rida, P. C.; Knudsen, B. S.; Kucuk, O.; Aneja, R., Docetaxel-induced polyploidization may underlie chemoresistance and disease relapse. Cancer Lett 2015, 367 (2), 89–92.

42. Bharadwaj, D.; Mandal, M., Senescence in polyploid giant cancer cells: A road that leads to chemoresistance. Cytokine Growth Factor Rev 2020, 52, 68–75.

43. Dent, R.; Trudeau, M.; Pritchard, K. I.; Hanna, W. M.; Kahn, H. K.; Sawka, C. A.; Lickley, L. A.; Rawlinson, E.; Sun, P.; Narod, S. A., Triple-negative breast cancer: clinical features and patterns of recurrence. Clin Cancer Res 2007, 13 (15 Pt 1), 4429–34.

44. Al-Mahmood, S.; Sapiezynski, J.; Garbuzenko, O. B.; Minko, T., Metastatic and triple-negative breast cancer: challenges and treatment options. Drug Deliv Transl Res 2018, 8 (5), 1483–1507.

45. Lissa, D.; Senovilla, L.; Rello-Varona, S.; Vitale, I.; Michaud, M.; Pietrocola, F.; Boileve, A.; Obrist, F.; Bordenave, C.; Garcia, P.; Michels, J.; Jemaa, M.; Kepp, O.; Castedo, M.; Kroemer, G., Resveratrol and aspirin eliminate tetraploid cells for anticancer chemoprevention. Proc Natl Acad Sci U S A 2014, 111 (8), 3020–5.

46. White-Gilbertson, S.; Lu, P.; Jones, C. M.; Chiodini, S.; Hurley, D.; Das, A.; Delaney, J. R.; Norris, J. S.; Voelkel-Johnson, C., Tamoxifen is a candidate first-in-class inhibitor of acid ceramidase that reduces amitotic division in polyploid giant cancer cells-Unrecognized players in tumorigenesis. Cancer Med 2020, 9 (9), 3142–3152.

47. Senovilla, L.; Vitale, I.; Martins, I.; Tailler, M.; Pailleret, C.; Michaud, M.; Galluzzi, L.; Adjemian, S.; Kepp, O.; Niso-Santano, M.; Shen, S.; Marino, G.; Criollo, A.; Boileve, A.; Job, B.; Ladoire, S.; Ghiringhelli, F.; Sistigu, A.; Yamazaki, T.; Rello-Varona, S.; Locher, C.; Poirier-Colame, V.; Talbot, M.; Valent, A.; Berardinelli, F.; Antoccia, A.; Ciccosanti, F.; Fimia, G. M.; Piacentini, M.; Fueyo, A.; Messina, N. L.; Li, M.; Chan, C. J.; Sigl, V.; Pourcher, G.; Ruckenstuhl, C.; Carmona-Gutierrez, D.; Lazar, V.; Penninger, J. M.; Madeo, F.; Lopez-Otin, C.; Smyth, M. J.; Zitvogel, L.; Castedo, M.; Kroemer, G., An immunosurveillance mechanism controls cancer cell ploidy. Science 2012, 337 (6102), 1678–84.

48. Boileve, A.; Senovilla, L.; Vitale, I.; Lissa, D.; Martins, I.; Metivier, D.; van den Brink, S.; Clevers, H.; Galluzzi, L.; Castedo, M.; Kroemer, G., Immunosurveillance against tetraploidization-induced colon tumorigenesis. Cell Cycle 2013, 12 (3), 473–9.

49. Zhang, X.; Yao, J.; Li, X.; Niu, N.; Liu, Y.; Hajek, R. A.; Peng, G.; Westin, S.; Sood, A. K.; Liu, J., Targeting polyploid giant cancer cells potentiates a therapeutic response and overcomes resistance to PARP inhibitors in ovarian cancer. Sci Adv 2023, 9 (29), eadf7195.

50. Vicente, J. J.; Khan, K.; Tillinghast, G.; McFaline-Figueroa, J. L.; Sancak, Y.; Stella, N., The microtubule targeting agent ST-401 triggers cell death in interphase and prevents the formation of polyploid giant cancer cells. J Transl Med 2024, 22 (1), 441.

51. Adibi, R.; Moein, S.; Gheisari, Y., Zoledronic acid targets chemo-resistant polyploid giant cancer cells. Sci Rep 2023, 13 (1), 419.

52. White-Gilbertson, S.; Lu, P.; Saatci, O.; Sahin, O.; Delaney, J. R.; Ogretmen, B.; Voelkel-Johnson, C., Transcriptome analysis of polyploid giant cancer cells and their progeny reveals a functional role for p21 in polyploidization and depolyploidization. J Biol Chem 2024, 300 (4), 107136.

53. White-Gilbertson, S.; Lu, P.; Esobi, I.; Echesabal-Chen, J.; Mulholland, P. J.; Gooz, M.; Ogretmen, B.; Stamatikos, A.; Voelkel-Johnson, C., Polyploid giant cancer cells are dependent on cholesterol for progeny formation through amitotic division. Sci Rep 2022, 12 (1), 8971.

54. You, B.; Xia, T.; Gu, M.; Zhang, Z.; Zhang, Q.; Shen, J.; Fan, Y.; Yao, H.; Pan, S.; Lu, Y.; Cheng, T.; Yang, Z.; He, X.; Zhang, H.; Shi, M.; Liu, D.; You, Y., AMPK-mTOR-Mediated Activation of Autophagy Promotes Formation of Dormant Polyploid Giant Cancer Cells. Cancer Res 2022, 82 (5), 846–858.

55. Zhang, S.; Mercado-Uribe, I.; Xing, Z.; Sun, B.; Kuang, J.; Liu, J., Generation of cancer stem-like cells through the formation of polyploid giant cancer cells. Oncogene 2014, 33 (1), 116–28.

56. Ullas, S.; Sinclair, C., Applications of Flow Cytometry in Drug Discovery and Translational Research. Int J Mol Sci 2024, 25 (7).

57. Long, F., Microscopy cell nuclei segmentation with enhanced U-Net. BMC Bioinformatics 2020, 21 (1), 8.

58. Garvey, C. M.; Spiller, E.; Lindsay, D.; Chiang, C. T.; Choi, N. C.; Agus, D. B.; Mallick, P.; Foo, J.; Mumenthaler, S. M., A high-content image-based method for quantitatively studying context-dependent cell population dynamics. Sci Rep 2016, 6, 29752.

59. Mzurikwao, D.; Khan, M. U.; Samuel, O. W.; Cinatl, J., Jr.; Wass, M.; Michaelis, M.; Marcelli, G.; Ang, C. S., Towards image-based cancer cell lines authentication using deep neural networks. Sci Rep 2020, 10 (1), 19857.

60. Zhou, M.; Ma, Y.; Chiang, C. C.; Rock, E. C.; Butler, S. C.; Anne, R.; Yatsenko, S.; Gong, Y.; Chen, Y. C., Single-cell morphological and transcriptome analysis unveil inhibitors of polyploid giant breast cancer cells in vitro. Commun Biol 2023, 6 (1), 1301.

61. Ma, Y.; Shih, C. H.; Cheng, J.; Chen, H. C.; Wang, L. J.; Tan, Y.; Zhang, Y.; Brown, D. D.; Oesterreich, S.; Lee, A. V.; Chiu, Y. C.; Chen, Y. C., High-Throughput Empirical and Virtual Screening To Discover Novel Inhibitors of Polyploid Giant Cancer Cells in Breast Cancer. Anal Chem 2025, 97 (10), 5498–5506.

62. Chen, H. C.; Wang, L. J.; Shih, C. H.; Ye, H.; Lai, Y. J.; Cheng, J.; Zhang, Y.; Ma, Y.; Habib, T.; Jhala, S. H.; Wang, H. C.; Chiu, Y. C.; Chen, Y. C., High-throughput drug screening for targeting polyploid cancer cells with an interactive web portal. Cancer Lett 2026, 642, 218289.

63. Holden, E.; Tarnok, A.; Popescu, G., Quantitative phase imaging for label-free cytometry. Cytometry A 2017, 91 (5), 407–411.

64. Kasprowicz, R.; Suman, R.; O’Toole, P., Characterising live cell behaviour: Traditional label-free and quantitative phase imaging approaches. Int J Biochem Cell Biol 2017, 84, 89–95.

65. Shaked, N. T.; Boppart, S. A.; Wang, L. V.; Popp, J., Label-free biomedical optical imaging. Nat Photonics 2023, 17 (12), 1031–1041.

66. Chen, B.; Yin, Z.; Ng, B. W.; Wang, D. M.; Tuan, R. S.; Bise, R.; Ker, D. F. E., Label-free live cell recognition and tracking for biological discoveries and translational applications. Npj Imaging 2024, 2 (1), 41.

67. Leggio, L.; Paterno, G.; Vivarelli, S.; Bonasera, A.; Pignataro, B.; Iraci, N.; Arrabito, G., Label-free approaches for extracellular vesicle detection. iScience 2023, 26 (11), 108105.

68. In Assay Guidance Manual, Markossian, S.; Grossman, A.; Baskir, H.; Arkin, M.; Auld, D.; Austin, C.; Baell, J.; Brimacombe, K.; Chung, T. D. Y.; Coussens, N. P.; Dahlin, J. L.; Devanarayan, V.; Foley, T. L.; Glicksman, M.; Gorshkov, K.; Grotegut, S.; Hall, M. D.; Hoare, S.; Inglese, J.; Iversen, P. W.; Lal-Nag, M.; Li, Z.; Manro, J. R.; McGee, J.; Norvil, A.; Pearson, M.; Riss, T.; Saradjian, P.; Sittampalam, G. S.; Tarselli, M. A.; Trask, O. J., Jr.; Weidner, J. R.; Wildey, M. J.; Wilson, K.; Xia, M.; Xu, X., Eds. Bethesda (MD), 2004.

69. Coussens, N. P.; Sittampalam, G. S.; Guha, R.; Brimacombe, K.; Grossman, A.; Chung, T. D. Y.; Weidner, J. R.; Riss, T.; Trask, O. J.; Auld, D.; Dahlin, J. L.; Devanaryan, V.; Foley, T. L.; McGee, J.; Kahl, S. D.; Kales, S. C.; Arkin, M.; Baell, J.; Bejcek, B.; Gal-Edd, N.; Glicksman, M.; Haas, J. V.; Iversen, P. W.; Hoeppner, M.; Lathrop, S.; Sayers, E.; Liu, H.; Trawick, B.; McVey, J.; Lemmon, V. P.; Li, Z.; McManus, O.; Minor, L.; Napper, A.; Wildey, M. J.; Pacifici, R.; Chin, W. W.; Xia, M.; Xu, X.; Lal-Nag, M.; Hall, M. D.; Michael, S.; Inglese, J.; Simeonov, A.; Austin, C. P., Assay Guidance Manual: Quantitative Biology and Pharmacology in Preclinical Drug Discovery. Clin Transl Sci 2018, 11 (5), 461–470.

70. Chiang, C. C.; Anne, R.; Chawla, P.; Shaw, R. M.; He, S.; Rock, E. C.; Zhou, M.; Cheng, J.; Gong, Y. N.; Chen, Y. C., Deep learning unlocks label-free viability assessment of cancer spheroids in microfluidics. Lab Chip 2024, 24 (12), 3169–3182.

71. Zhang, Z.; Chen, L.; Wang, Y.; Zhang, T.; Chen, Y. C.; Yoon, E., Label-Free Estimation of Therapeutic Efficacy on 3D Cancer Spheres Using Convolutional Neural Network Image Analysis. Anal Chem 2019, 91 (21), 14093–14100.

72. Christiansen, E. M.; Yang, S. J.; Ando, D. M.; Javaherian, A.; Skibinski, G.; Lipnick, S.; Mount, E.; O’Neil, A.; Shah, K.; Lee, A. K.; Goyal, P.; Fedus, W.; Poplin, R.; Esteva, A.; Berndl, M.; Rubin, L. L.; Nelson, P.; Finkbeiner, S., In Silico Labeling: Predicting Fluorescent Labels in Unlabeled Images. Cell 2018, 173 (3), 792–803 e19.

73. Waliman, M.; Johnson, R. L.; Natesan, G.; Peinado, N. A.; Tan, S.; Santella, A.; Hong, R. L.; Shah, P. K., Automated cell lineage reconstruction using label-free 4D microscopy. Genetics 2024, 228 (2).

74. Hu, C.; He, S.; Lee, Y. J.; He, Y.; Kong, E. M.; Li, H.; Anastasio, M. A.; Popescu, G., Live-dead assay on unlabeled cells using phase imaging with computational specificity. Nat Commun 2022, 13 (1), 713.

75. Hartnett, E. B.; Zhou, M.; Gong, Y. N.; Chen, Y. C., LANCE: a Label-Free Live Apoptotic and Necrotic Cell Explorer Using Convolutional Neural Network Image Analysis. Anal Chem 2022, 94 (43), 14827–14834.

76. Kobayashi, H.; Lei, C.; Wu, Y.; Mao, A.; Jiang, Y.; Guo, B.; Ozeki, Y.; Goda, K., Label-free detection of cellular drug responses by high-throughput bright-field imaging and machine learning. Sci Rep 2017, 7 (1), 12454.

77. Pina, R.; Santos-Diaz, A. I.; Orta-Salazar, E.; Aguilar-Vazquez, A. R.; Mantellero, C. A.; Acosta-Galeana, I.; Estrada-Mondragon, A.; Prior-Gonzalez, M.; Martinez-Cruz, J. I.; Rosas-Arellano, A., Ten Approaches That Improve Immunostaining: A Review of the Latest Advances for the Optimization of Immunofluorescence. Int J Mol Sci 2022, 23 (3).

78. Laberiano-Fernandez, C.; Hernandez-Ruiz, S.; Rojas, F.; Parra, E. R., Best Practices for Technical Reproducibility Assessment of Multiplex Immunofluorescence. Front Mol Biosci 2021, 8, 660202.

79. Laissue, P. P.; Alghamdi, R. A.; Tomancak, P.; Reynaud, E. G.; Shroff, H., Assessing phototoxicity in live fluorescence imaging. Nat Methods 2017, 14 (7), 657–661.

80. Hoebe, R. A.; Van Oven, C. H.; Gadella, T. W., Jr.; Dhonukshe, P. B.; Van Noorden, C. J.; Manders, E. M., Controlled light-exposure microscopy reduces photobleaching and phototoxicity in fluorescence live-cell imaging. Nat Biotechnol 2007, 25 (2), 249–53.

81. He, S.; Sillah, M.; Cole, A. R.; Uboveja, A.; Aird, K. M.; Chen, Y. C.; Gong, Y. N., D-MAINS: A Deep-Learning Model for the Label-Free Detection of Mitosis, Apoptosis, Interphase, Necrosis, and Senescence in Cancer Cells. Cells 2024, 13 (12).

82. Levkoff, L. H.; Marshall, G. P., 2nd; Ross, H. H.; Caldeira, M.; Reynolds, B. A.; Cakiroglu, M.; Mariani, C. L.; Streit, W. J.; Laywell, E. D., Bromodeoxyuridine inhibits cancer cell proliferation in vitro and in vivo. Neoplasia 2008, 10 (8), 804–16.

83. Netuschil, L.; Auschill, T. M.; Sculean, A.; Arweiler, N. B., Confusion over live/dead stainings for the detection of vital microorganisms in oral biofilms--which stain is suitable? BMC Oral Health 2014, 14, 2.

84. Smale, S. T., Luciferase assay. Cold Spring Harb Protoc 2010, 2010 (5), pdb prot5421.

85. Cheng, Y. H.; Chen, Y. C.; Brien, R.; Yoon, E., Scaling and automation of a high-throughput single-cell-derived tumor sphere assay chip. Lab Chip 2016, 16 (19), 3708–17.

86. Chen, Y. C.; Zhang, Z.; Yoon, E., Early Prediction of Single-Cell Derived Sphere Formation Rate Using Convolutional Neural Network Image Analysis. Anal Chem 2020, 92 (11), 7717–7724.

87. Carpenter, A. E.; Jones, T. R.; Lamprecht, M. R.; Clarke, C.; Kang, I. H.; Friman, O.; Guertin, D. A.; Chang, J. H.; Lindquist, R. A.; Moffat, J.; Golland, P.; Sabatini, D. M., CellProfiler: image analysis software for identifying and quantifying cell phenotypes. Genome Biol 2006, 7 (10), R100.

88. Chen T, G. C., XGBoost: a scalable tree boosting system. In Proc 22nd ACM SIGKDD (KDD ‘16), 2016; pp 785–794.

89. Guolin Ke, Q. M., Thomas Finley, Taifeng Wang, Wei Chen, Weidong Ma, Qiwei Ye, Tie-Yan Liu, LightGBM: A Highly Efficient Gradient Boosting Decision Tree. In Adv Neural Inf Process Syst 30 (NIPS 2017), 2017; pp 3146–3154.

90. Liudmila Prokhorenkova, G. G., Aleksandr Vorobev, Anna Veronika Dorogush, Andrey Gulin, CatBoost: unbiased boosting with categorical features. In Adv Neural Inf Process Syst 31 (NeurIPS 2018), 2018; pp 6638–6648.

91. Hollmann, N.; Muller, S.; Purucker, L.; Krishnakumar, A.; Korfer, M.; Hoo, S. B.; Schirrmeister, R. T.; Hutter, F., Accurate predictions on small data with a tabular foundation model. Nature 2025, 637 (8045), 319–326.

92. Love, M. I.; Huber, W.; Anders, S., Moderated estimation of fold change and dispersion for RNA-seq data with DESeq2. Genome Biol 2014, 15 (12), 550.

93. Langmead, B.; Salzberg, S. L., Fast gapped-read alignment with Bowtie 2. Nat Methods 2012, 9 (4), 357–9.

94. Blimkie, T. M.; An, A.; Hancock, R. E. W., Facilitating pathway and network based analysis of RNA-Seq data with pathlinkR. PLoS Comput Biol 2024, 20 (9), e1012422.

95. Breuer, K.; Foroushani, A. K.; Laird, M. R.; Chen, C.; Sribnaia, A.; Lo, R.; Winsor, G. L.; Hancock, R. E.; Brinkman, F. S.; Lynn, D. J., InnateDB: systems biology of innate immunity and beyond--recent updates and continuing curation. Nucleic Acids Res 2013, 41 (Database issue), D1228–33.

96. Ragueneau, E.; Gong, C.; Sinquin, P.; Sevilla, C.; Beavers, D.; Grentner, A.; Griss, J.; Hogue, G. F. J.; Li, N. T.; Matthews, L.; May, B.; Milacic, M.; Mohammadi, H.; Petryszak, R.; Rothfels, K.; Shamovsky, V.; Stephan, R.; Tiwari, K.; Weiser, J.; Wright, A.; Gillespie, M.; Wu, G.; Stein, L.; Hermjakob, H.; D’Eustachio, P., The Reactome Knowledgebase 2026. Nucleic Acids Res 2026, 54 (D1), D673–D681.

97. Yu, G.; He, Q. Y., ReactomePA: an R/Bioconductor package for reactome pathway analysis and visualization. Mol Biosyst 2016, 12 (2), 477–9.

98. Stringer, C.; Wang, T.; Michaelos, M.; Pachitariu, M., Cellpose: a generalist algorithm for cellular segmentation. Nat Methods 2021, 18 (1), 100–106.

99. Sandu, C.; Ngounou Wetie, A. G.; Darie, C. C.; Steller, H., Thiostrepton, a natural compound that triggers heat shock response and apoptosis in human cancer cells: a proteomics investigation. Adv Exp Med Biol 2014, 806, 443–51.

100. Xie, Y.; Hou, W.; Song, X.; Yu, Y.; Huang, J.; Sun, X.; Kang, R.; Tang, D., Ferroptosis: process and function. Cell Death Differ 2016, 23 (3), 369–79.

101. Wang, H.; Lin, D. F.; Yu, Q. Q.; Li, Z. Q.; Lenahan, C.; Dong, Y.; Wei, Q. C.; Shao, A. W., A Promising Future of Ferroptosis in Tumor Therapy. Frontiers in Cell and Developmental Biology 2021, 09.

102. Chang, K. Y.; Tsai, S. Y.; Wu, C. M.; Yen, C. J.; Chuang, B. F.; Chang, J. Y., Novel phosphoinositide 3-kinase/mTOR dual inhibitor, NVP-BGT226, displays potent growth-inhibitory activity against human head and neck cancer cells in vitro and in vivo. Clin Cancer Res 2011, 17 (22), 7116–26.

103. Glienke, W.; Maute, L.; Wicht, J.; Bergmann, L., The dual PI3K/mTOR inhibitor NVP-BGT226 induces cell cycle arrest and regulates Survivin gene expression in human pancreatic cancer cell lines. Tumour Biol 2012, 33 (3), 757–65.

104. Markman, B.; Tabernero, J.; Krop, I.; Shapiro, G. I.; Siu, L.; Chen, L. C.; Mita, M.; Melendez Cuero, M.; Stutvoet, S.; Birle, D.; Anak, O.; Hackl, W.; Baselga, J., Phase I safety, pharmacokinetic, and pharmacodynamic study of the oral phosphatidylinositol-3-kinase and mTOR inhibitor BGT226 in patients with advanced solid tumors. Ann Oncol 2012, 23 (9), 2399–2408.

105. Marumoto, T.; Zhang, D.; Saya, H., Aurora-A - a guardian of poles. Nat Rev Cancer 2005, 5 (1), 42–50.

106. McIntosh, J. R.; Grishchuk, E. L.; West, R. R., Chromosome-microtubule interactions during mitosis. Annu Rev Cell Dev Biol 2002, 18, 193–219.

107. Szwed, A.; Kim, E.; Jacinto, E., Regulation and metabolic functions of mTORC1 and mTORC2. Physiol Rev 2021, 101 (3), 1371–1426.

108. Hermann, J.; Bortecen, T.; Kalis, R.; Kowar, A.; Pechincha, C.; Vogt, V.; Schneider, M.; Helm, D.; Krijgsveld, J.; Loayza-Puch, F.; Zuber, J.; Palm, W., mTORC1 cooperates with tRNA wobble modification to sustain the protein synthesis machinery. Nat Commun 2025, 16 (1), 4201.

109. Tan, S.; Li, H.; Zhang, W.; Shao, Y.; Liu, Y.; Guan, H.; Wu, J.; Kang, Y.; Zhao, J.; Yu, Q.; Gu, Y.; Ding, K.; Zhang, M.; Qian, W.; Zhu, Y.; Cai, H.; Chen, C.; Lobie, P. E.; Zhao, X.; Sun, J.; Zhu, T., NUDT21 negatively regulates PSMB2 and CXXC5 by alternative polyadenylation and contributes to hepatocellular carcinoma suppression. Oncogene 2018, 37 (35), 4887–4900.

110. Balaji, A.; Hall, S.; Johnson, R.; Zhu, J.; Ellis, L.; McHugh, C. A., MALAT1 regulates mRNA processing through sequence dependent RNA-RNA and RNA-protein interactions. Nucleic Acids Res 2025, 53 (15).

111. Peterlin, B. M.; Brogie, J. E.; Price, D. H., 7SK snRNA: a noncoding RNA that plays a major role in regulating eukaryotic transcription. Wiley Interdiscip Rev RNA 2012, 3 (1), 92–103.

