## Supplementary Information (Methods and Tables S1-S9) for "Deep Learning–Enabled Label-Free Quantification of Polyploid Breast Cancer Cells"

Yu-Chih Chen, Ph.D.

5115 Centre Ave, Pittsburgh, PA 15232, USA

Tel: +1-412-623-7701; E-mail: [cheny25@upmc.edu](mailto:cheny25@upmc.edu)

**Supplementary Methods**

**Cell culture**

We cultured MDA-MB-231 cells in Dulbecco’s Modified Eagle Medium (DMEM, Gibco 11995) supplemented with 10% fetal bovine serum (FBS, Gibco 16000), 1% GlutaMax (Gibco 35050), 1% penicillin/streptomycin (pen/strep, Gibco 15070), and 0.1% plasmocin (InvivoGen ant-mpp). SUM149 cells were cultured in F-12 medium (Gibco 11765) supplemented with 5% FBS (Gibco 16000), 1% pen/strep (Gibco 15070), 1% GlutaMax (Gibco 35050), 1 μg/mL hydrocortisone (Sigma H4001), 5 μg/mL insulin (Sigma I6634), and 0.1% Plasmocin (InvivoGen ant-mpp). MDA-MB-231 and SUM149 cells were obtained from Dr. Gary Luker’s lab at the University of Michigan. All cell cultures were maintained at 37 °C in a humidified incubator with 5% CO2 and passaged upon reaching over 80% confluency. All cell lines were cultured with a mycoplasma antibiotic Plasmocin.

**Image acquisition**

Cells in 96-well plates were imaged using an inverted Nikon Ti2E microscope. Brightfield and fluorescence images were captured with 4x or 10x objective lenses and a Hamamatsu ORCA-Fusion Gen-III SCMOS monochrome camera. Each field of view covers approximately 14 mm^2^, accommodating up to 10,000 cells per image under the 4x lens. Phase-contrast images were acquired for label-free detection, while fluorescence microscopy served as the ground truth. Hoechst-stained nuclei were imaged using a DAPI filter set, and live and dead cells were detected using FITC and TRITC filter sets, respectively.

**Feature selection and feature-set comparison**

The 43 features were selected from 241 CellProfiler measurements as summarized in **Table S1** and are listed in **Table S2**. To test whether reducing the feature set affected accuracy, we compared the final 43 features with the full cleaned set of 84 phase-contrast features, using identical training wells and cross-validation folds. The 84 features are those remaining after **Table S1** steps 1 to 5 (removal of non-measurement columns, features with missing values or zero variance, and orientation- or position-dependent shape features, and averaging of texture directions), before correlation grouping. The final set differs from the full set by **Table S1** steps 6 to 8: correlation grouping, removal of features strongly correlated with cell area, and exclusion of AreaShape_Extent. The full set performed slightly better for the feature model alone, but in the combined CNN + features model used throughout this work the difference was negligible (84 vs 43 features: AUC 0.994 vs 0.994 and specificity at 90% sensitivity 0.987 vs 0.985 on held-out training fields; AUC 0.984 vs 0.984 and specificity 0.964 vs 0.959 on the unseen SUM149 cell line; **Table S6**). We therefore retained the 43-feature set, which avoids collinearity among features and permits the per-feature interpretation in **Fig. 2F**.

**Supplementary Tables**

**Table S1. Feature selection from CellProfiler measurements.** Sequential filtering of the 241 per-cell measurements extracted from phase-contrast images to the 43 features used for the feature model. Texture features were measured at offsets of 3 and 10 pixels and averaged over four directions (0°, 45°, 90° and 135°). Counts are the number of features remaining after each step. No step used PGCC labels; correlations (steps 6 and 7) were computed on 16,535 unlabeled MDA-MB-231 cells from all wells of one experiment. Grouping (|ρ| ≥ 0.95) and size-proxy removal (|ρ| ≥ 0.9 with cell area) used separate thresholds.

| Step | Action | Features left |
| --- | --- | --- |
| 1 | All CellProfiler output columns | 241 |
| 2 | Removed non-measurement columns (image and object identifiers, location coordinates) | 213 |
| 3 | Removed features with missing values or zero variance | 204 |
| 4 | Removed 42 shape features that depend on cell orientation or position (orientation; spatial, central and normalized moments; inertia tensor components) | 162 |
| 5 | Averaged each texture feature over the four directions (0°, 45°, 90°, 135°), reducing 104 texture features to 26 | 84 |
| 6 | Grouped features with Spearman \|ρ\| ≥ 0.95 (complete-linkage clustering) and kept the most central member of each group; within the size group, cell area was kept | 47 |
| 7 | Removed three other features strongly correlated with cell area (Spearman \|ρ\| ≥ 0.9; maximum Feret diameter, maximum radius and integrated edge intensity); cell area itself was retained | 44 |
| 8 | Removed AreaShape_Extent, which depends on cell orientation because it uses an axis-aligned bounding box | 43 |

**Table S2. The 43 morphological features used for label-free PGCC classification.** Features were extracted by CellProfiler from the phase-contrast channel within each Cellpose cell mask; intensity features were normalized to the background brightness of each field. Category, CellProfiler module (shape, intensity, texture or granularity). Texture features are averages over four directions at the indicated pixel offset. AUC, single-feature area under the ROC curve on training fields; direction, whether values are higher (↑) or lower (↓) in PGCCs than in non-PGCCs.

| **Rank** | **Feature** | **CellProfiler name** | **Category** | **AUC** | **Direction** |
| --- | --- | --- | --- | --- | --- |
| 1 | Cell area | AreaShape_Area | Shape | 0.912 | ↑ |
| 2 | Edge intensity, mean | Intensity_MeanIntensityEdge_Phase | Intensity | 0.783 | ↓ |
| 3 | Texture correlation (10 px) | Texture_Correlation_Phase_10_avg | Texture | 0.758 | ↑ |
| 4 | Texture angular second moment (3 px) | Texture_AngularSecondMoment_Phase_3_avg | Texture | 0.754 | ↑ |
| 5 | Texture difference entropy (3 px) | Texture_DifferenceEntropy_Phase_3_avg | Texture | 0.750 | ↓ |
| 6 | Intensity, mass displacement | Intensity_MassDisplacement_Phase | Intensity | 0.733 | ↑ |
| 7 | Texture variance (10 px) | Texture_Variance_Phase_10_avg | Texture | 0.726 | ↓ |
| 8 | Granularity (scale 1) | Granularity_1_Phase | Granularity | 0.723 | ↑ |
| 9 | Edge intensity, std | Intensity_StdIntensityEdge_Phase | Intensity | 0.721 | ↓ |
| 10 | Edge intensity, min | Intensity_MinIntensityEdge_Phase | Intensity | 0.692 | ↓ |
| 11 | Edge intensity, max | Intensity_MaxIntensityEdge_Phase | Intensity | 0.685 | ↓ |
| 12 | Texture information measure 1 (3 px) | Texture_InfoMeas1_Phase_3_avg | Texture | 0.681 | ↑ |
| 13 | Texture information measure 1 (10 px) | Texture_InfoMeas1_Phase_10_avg | Texture | 0.677 | ↑ |
| 14 | Granularity (scale 2) | Granularity_2_Phase | Granularity | 0.636 | ↓ |
| 15 | Granularity (scale 7) | Granularity_7_Phase | Granularity | 0.634 | ↓ |
| 16 | Granularity (scale 12) | Granularity_12_Phase | Granularity | 0.595 | ↓ |
| 17 | Texture correlation (3 px) | Texture_Correlation_Phase_3_avg | Texture | 0.586 | ↓ |
| 18 | Compactness | AreaShape_Compactness | Shape | 0.570 | ↑ |
| 19 | Granularity (scale 8) | Granularity_8_Phase | Granularity | 0.568 | ↓ |
| 20 | Granularity (scale 10) | Granularity_10_Phase | Granularity | 0.564 | ↓ |
| 21 | Granularity (scale 4) | Granularity_4_Phase | Granularity | 0.562 | ↑ |
| 22 | Intensity, mean | Intensity_MeanIntensity_Phase | Intensity | 0.559 | ↓ |
| 23 | Granularity (scale 16) | Granularity_16_Phase | Granularity | 0.548 | ↑ |
| 24 | Intensity, lower quartile | Intensity_LowerQuartileIntensity_Phase | Intensity | 0.543 | ↑ |
| 25 | Granularity (scale 14) | Granularity_14_Phase | Granularity | 0.539 | ↑ |
| 26 | Granularity (scale 3) | Granularity_3_Phase | Granularity | 0.538 | ↓ |
| 27 | Eccentricity | AreaShape_Eccentricity | Shape | 0.536 | ↓ |
| 28 | Granularity (scale 5) | Granularity_5_Phase | Granularity | 0.535 | ↑ |
| 29 | Intensity, min | Intensity_MinIntensity_Phase | Intensity | 0.534 | ↓ |
| 30 | Granularity (scale 11) | Granularity_11_Phase | Granularity | 0.526 | ↑ |
| 31 | Solidity | AreaShape_Solidity | Shape | 0.524 | ↓ |
| 32 | Granularity (scale 9) | Granularity_9_Phase | Granularity | 0.517 | ↓ |
| 33 | Granularity (scale 15) | Granularity_15_Phase | Granularity | 0.515 | ↓ |
| 34 | Hu moment 6 | AreaShape_HuMoment_6 | Shape | 0.515 | ↓ |
| 35 | Hu moment 0 | AreaShape_HuMoment_0 | Shape | 0.512 | ↓ |
| 36 | Hu moment 5 | AreaShape_HuMoment_5 | Shape | 0.512 | ↓ |
| 37 | Granularity (scale 13) | Granularity_13_Phase | Granularity | 0.512 | ↑ |
| 38 | Hu moment 4 | AreaShape_HuMoment_4 | Shape | 0.508 | ↓ |
| 39 | Intensity, max | Intensity_MaxIntensity_Phase | Intensity | 0.506 | ↑ |
| 40 | Hu moment 2 | AreaShape_HuMoment_2 | Shape | 0.504 | ↑ |
| 41 | Granularity (scale 6) | Granularity_6_Phase | Granularity | 0.502 | ↑ |
| 42 | Euler number | AreaShape_EulerNumber | Shape | 0.501 | ↓ |
| 43 | Hu moment 3 | AreaShape_HuMoment_3 | Shape | 0.500 | ↓ |

**Table S3. Effect of feature-set reduction on classification performance.** Logistic feature model trained on 84, 44 or 43 features (identical wells and folds), alone and combined with the CNN, evaluated on held-out training fields and on unseen SUM149. The 44 and 43 sets differ only by AreaShape_Extent. Spec90, specificity at 90% sensitivity.

| **Feature set** | **Features** | **Training fields, features alone AUC / Spec90** | **Training fields, + CNN AUC / Spec90** | **SUM149, features alone AUC / Spec90** | **SUM149, + CNN AUC / Spec90** |
| --- | --- | --- | --- | --- | --- |
| Full cleaned set | 84 | 0.992 / 0.983 | 0.994 / 0.987 | 0.983 / 0.954 | 0.984 / 0.964 |
| After correlation grouping | 44 | 0.991 / 0.980 | 0.994 / 0.985 | 0.976 / 0.931 | 0.984 / 0.960 |
| Final set (paper) | 43 | 0.990 / 0.980 | 0.994 / 0.985 | 0.976 / 0.935 | 0.984 / 0.959 |

**Table S4. Effect of CNN depth on classification performance.** CNNs with three, four, or six convolutional blocks (3 × 3 convolutions with ReLU activation and 2 × 2 max pooling; filter counts doubling from 16) were trained with the training procedure, data, and five-round fold assignment identical to those of the five-block model used in this work, and evaluated on the same held-out training fields. All architectures performed comparably (AUC 0.986 to 0.988; specificity at 90% sensitivity 0.968 to 0.972), and the five-block architecture, specified before this comparison, was retained. Parameters, trainable parameters in millions; deeper variants contain fewer parameters because additional pooling reduces the input dimension of the first fully connected layer. Spec90, specificity at 90% sensitivity. n.s., not significantly different from the five-block model (paired field-level bootstrap, 10,000 resamples; difference 95% CI includes 0).

| **Architecture** | **Parameters (M)** | **AUC** | **Spec90** |
| --- | --- | --- | --- |
| 5 blocks (paper) | 1.57 | 0.988 | 0.971 |
| 3 blocks | 4.74 | 0.986 n.s. | 0.968 n.s. |
| 4 blocks | 2.46 | 0.987 n.s. | 0.968 n.s. |
| 6 blocks | 2.16 | 0.988 n.s. | 0.972 n.s. |

**Table S5.** Cell-level AUC on 4× images before and after recalibrating the feature model. Before: 10× models applied unchanged (combined score, unweighted mean). After: logistic feature model refit on fields 1 to 3 of each well; the combined score weights the CNN by 0.1 and the refit feature model by 0.9 (weight selected on the calibration fields). Both are evaluated on the four fields per treatment shown in Fig. 5. The CNN is the 10× model, unchanged.

| **Treatment** | **Cells (PGCCs), after** | **Features: before → after** | **CNN**  **(unchanged)** | **CNN + features: before → after** |
| --- | --- | --- | --- | --- |
| Control | 16,012 (1,529) | 0.601 → 0.936 | 0.724 | 0.724 → 0.936 |
| Docetaxel | 2,705 (625) | 0.511 → 0.992 | 0.959 | 0.941 → 0.993 |
| Paclitaxel | 2,125 (320) | 0.619 → 0.997 | 0.971 | 0.956 → 0.997 |
| Alisertib | 2,867 (2,572) | 0.408 → 0.995 | 0.944 | 0.853 → 0.985 |
| Tozasertib | 2,705 (2,378) | 0.414 → 0.994 | 0.957 | 0.884 → 0.993 |
| RSL3 | 2,731 (111) | 0.741 → 0.999 | 0.972 | 0.928 → 0.999 |

**Table S6. Effect of adding a training condition.** The final model (control, docetaxel and alisertib from two experiments) was compared with a model additionally trained on paclitaxel-treated cells from the second experiment (1,073 cells, 209 PGCCs). Values are pooled held-out predictions from five-round field-level cross-validation, evaluated on the 20,198 training cells shared by both models. Δ, difference in the combined model with 95% CI (field-level bootstrap, 2,000 resamples); n.s., not significant. Spec90, specificity at 90% sensitivity.

| **Training set** | **Features alone AUC / Spec90** | **CNN alone AUC / Spec90** | **CNN + features AUC / Spec90** | **ΔAUC (95% CI)** | **ΔSpec90 (95% CI)** |
| --- | --- | --- | --- | --- | --- |
| Final (paper) | 0.990 / 0.978 | 0.987 / 0.971 | 0.994 / 0.985 | – | – |
| + Paclitaxel | 0.990 / 0.980 | 0.988 / 0.973 | 0.994 / 0.986 | +0.0003 (−0.0003, 0.0009) n.s. | +0.0009 (−0.0007, 0.0028) n.s. |

**Table S7. Contribution of cell area to the feature model.** Logistic feature model trained with all 43 features or with cell area removed (42 features), using the training wells and five-round field-level fold assignment of the final model; pooled held-out predictions on training fields. Removing cell area reduced performance but still far exceeded cell size alone (specificity 0.571 at 90% sensitivity; Fig. 2D), indicating that the remaining features carry PGCC information beyond size. Spec90, specificity at 90% sensitivity.

| **Feature set** | **Features** | **AUC** | **Spec90** |
| --- | --- | --- | --- |
| All features (paper) | 43 | 0.990 | 0.980 |
| Without cell area | 42 | 0.970 | 0.933 |

**Table S8. Cells analyzed per treatment in the ROC panels (Figs. 3B, 4B and 5B).** Number of image fields, cells scored and reference PGCCs for each treatment in each test set: Fig. 3, unseen MDA-MB-231 wells at 10X; Fig. 4, SUM149 at 10X; Fig. 5, MDA-MB-231 at 4X. Reference PGCCs are cells with a nuclear area of at least 1,875 px by fluorescence microscopy. The percentage is the share of cells scored. For Fig. 5, only fields not used for calibration are included (fields 1 to 3 of each well were used for calibration).

| **Figure** | **Treatment** | **Fields** | **Cells** | **Reference PGCCs (%)** |
| --- | --- | --- | --- | --- |
| **Fig. 3**, MDA-MB-231, 10X | Paclitaxel | 4 | 256 | 45 (17.6) |
|  | Thiostrepton | 4 | 273 | 7 (2.6) |
|  | Carfilzomib | 4 | 1,014 | 4 (0.4) |
|  | Tozasertib | 4 | 505 | 459 (90.9) |
|  | RSL3 | 4 | 950 | 31 (3.3) |
|  | NVP-BGT226 | 4 | 936 | 0 (0.0)^a^ |
| **Fig. 4**, SUM149, 10X | Control | 4 | 3,188 | 10 (0.3) |
|  | Docetaxel | 4 | 617 | 188 (30.5) |
|  | Paclitaxel | 4 | 467 | 111 (23.8) |
|  | Alisertib | 4 | 1,208 | 80 (6.6) |
|  | Thiostrepton | 4 | 176 | 0 (0.0)^a^ |
|  | NVP-BGT226 | 4 | 326 | 5 (1.5) |
| **Fig. 5**, MDA-MB-231, 4X | Control | 4 | 16,012 | 1,529 (9.5) |
|  | Docetaxel | 4 | 2,705 | 625 (23.1) |
|  | Paclitaxel | 4 | 2,125 | 320 (15.1) |
|  | Alisertib | 4 | 2,867 | 2,572 (89.7) |
|  | Tozasertib | 4 | 2,705 | 2,378 (87.9) |
|  | RSL3 | 4 | 2,731 | 111 (4.1) |

^a^ No reference PGCCs, so no ROC curve could be drawn.

**Table S9. Cells per field in the PGCC bar panels (Figs. 3C and D, 4C and D, 5C and D).** Image fields shown for each treatment and the mean ± SD number of cells per field over those fields (n = 4 per treatment). The same fields were used for comparing all methods.

| **Figure** | **Treatment** | **Cells per field (mean ± SD)** |
| --- | --- | --- |
| **Fig. 3**, MDA-MB-231, 10X | Paclitaxel | 64.0 ± 24.5 |
|  | Thiostrepton | 68.3 ± 26.7 |
|  | Carfilzomib | 253.5 ± 81.6 |
|  | Tozasertib | 126.3 ± 14.4 |
|  | RSL3 | 237.5 ± 59.6 |
|  | NVP-BGT226 | 234.0 ± 87.3 |
| **Fig. 4**, SUM149, 10X | Control | 797.0 ± 95.4 |
|  | Docetaxel | 154.3 ± 19.0 |
|  | Paclitaxel | 116.8 ± 52.4 |
|  | Alisertib | 302.0 ± 74.0 |
|  | Thiostrepton | 44.0 ± 17.4 |
|  | NVP-BGT226 | 81.5 ± 31.3 |
| **Fig. 5**, MDA-MB-231, 4X | Control | 4,003.0 ± 566.5 |
|  | Docetaxel | 676.3 ± 38.1 |
|  | Paclitaxel | 531.3 ± 47.6 |
|  | Alisertib | 716.8 ± 39.4 |
|  | Tozasertib | 676.3 ± 14.2 |
|  | RSL3 | 682.8 ± 198.0 |
